# Microscopy-based CRISPR screening reveals transcriptional control of cilia disassembly via an NF-κB–STAGA–HEF1 axis

**DOI:** 10.64898/2026.12.10.773114

**Authors:** Jingbo Sun, Qianqian Ma, Tristan B. Swangstu, Deniz Seven, David K. Breslow

## Abstract

Primary cilia are dynamic cellular structures whose assembly and disassembly is tightly regulated. Despite progress in understanding how cilia assemble and how defective assembly causes ciliopathies, the mechanisms governing cilia disassembly remain poorly defined. Here, we apply microscopy-based pooled CRISPR screening in a series of genome-wide and targeted screens to identify regulators of cilia disassembly. Through automated microscopy, AI-based image analysis, photolabeling of cells with aberrant cilia retention, and FACS-based recovery of photo-labeled mutants, we identify pathways and complexes that promote cilia disassembly. Specifically, we define a transcriptional response, dependent on calcium signaling, the NF-κB pathway, and the STAGA complex, that drives cilia disassembly via on-demand production of HEF1/NEDD9, a key disassembly mediator. This pathway is engaged by established inducers of disassembly that signal through GPCRs as well as by TNFα, a newly identified stimulus. These findings thus link inflammatory signaling to cilia disassembly. Additionally, we find that UFMylation and the COP1 ubiquitin ligase post-translationally regulate cilia disassembly and that microcephaly-causing mutations in associated components impair disassembly. Taken together, these findings provide mechanistic insights into cilia disassembly, reveal a new function of NF-κB signaling, and implicate defective disassembly in disease. More broadly, this study highlights the power of microscopy-based CRISPR screening to illuminate cellular processes.

**Significance statement:** Primary cilia play critical roles in cell signaling. However, cilia are disassembled in coordination with key cellular processes including cell division and differentiation. Because the mechanisms governing cilia disassembly remain incompletely understood, we used here microscopy-based, genome-wide CRISPR screening to systematically identify cilia disassembly regulators. From screen hits, we find that the STAGA transcriptional coactivator complex collaborates with NF-κB signaling to trigger a gene expression program needed for cilia disassembly, with HEF1/NEDD9 as a key target. We additionally show that the UFMylation pathway and COP1 ubiquitin ligase are needed for cilia disassembly and that disease-linked mutations in associated genes cause defective disassembly. Together, these findings increase our understanding of cilia disassembly and illustrate the power of microscopy-based CRISPR screening.

## Introduction

The primary cilium is a cell-surface compartment that serves as an organizing center for diverse signaling pathways (1, 2). Cilia fulfill these signaling roles across a range of eukaryotic species and human cell types; however, primary cilia are not present in all cells or at all times. Instead, cilia are assembled and disassembled in coordination with key cellular processes, such as the cell cycle and cell differentiation (3–6). The importance of cilium assembly is illustrated by multisystemic developmental disorders known collectively as ciliopathies, which are often due to defective ciliogenesis (7, 8). However, despite progress in understanding ciliogenesis, we have limited understanding of the mechanisms governing cilium disassembly and of how altered disassembly contributes to disease.

Primary cilia are assembled upon the mother centriole and have a complex architecture including a microtubule-based axoneme and a surrounding ciliary membrane (9–11). Several machineries that modify the axoneme and remodel the ciliary membrane contribute to cilia disassembly, including depolymerizing kinesins, the tubulin deacetylase HDAC6, and mediators of membrane scission (3, 5, 12–15). These factors are in turn regulated by upstream components including the SARM1 NADase, Aurora A and NEK2 kinases, and cytoplasmic calcium signaling (12, 16–18). While such components have the potential to confer rapid post-translational regulation of disassembly, it is notable that disassembly often occurs over several hours or more (12, 16, 19). Whether and how transcriptional responses may also contribute to cilia disassembly remains poorly understood.

To ensure disassembly occurs under appropriate physiologic conditions, the activity of cilia disassembly mediators is tightly regulated. For example, cilia present in quiescent or interphase cells are almost always disassembled prior to mitosis – likely due to robust linkages between mitogenic signaling and the disassembly machinery (3, 20). In this context, lysophosphatidic acid (LPA) is a serum mitogen that acts through the LPAR1 receptor to induce cilia disassembly as quiescent cells re-enter the cell cycle (21, 22). Additionally, the F2R G protein-coupled receptor (GPCR) triggers cilia disassembly when proteolytically activated by thrombin (18). These two receptors act through a shared downstream signaling pathway involving the SARM1, Ryanodine Receptors, and calcium signaling to activate disassembly mediators such as Aurora A (18). How cilia disassembly is induced in other contexts remains incompletely understood. Similarly, although some stimuli and receptors that promote disassembly have been characterized, it is likely that additional signals and mechanisms are used to enable flexible regulation of ciliation across diverse physiologic conditions.

The importance of cilia disassembly is illustrated by emerging links between altered disassembly and disease. When excessive disassembly occurs, the resulting disruption of ciliary signaling can impair tissue patterning and homeostasis, potentially causing developmental disorders or tumorigenesis (3, 18, 23–26). Conversely, reduced disassembly can cause sustained ciliary signaling, which contributes to cancers such as medulloblastoma (27–29). Defective disassembly has also been linked to developmental defects. For example, inactivating mutations in several disassembly mediators alter cortical development and cause human microcephaly (3, 22, 30–32).

Here, we sought to address key gaps in our understanding of cilia disassembly through genome-wide CRISPR screening. Although such functional genomic approaches have typically been difficult to apply to imaging-defined phenotypes such as ciliation state, we used here a recently developed platform for high-performance, microscopy-based CRISPR screening (33). From a series of genome-wide and targeted screens, we identified previously unknown mediators of cilia disassembly, including the UFMylation machinery, the COP1 ubiquitin ligase, and the STAGA transcriptional co-activator complex. We further establish that microcephaly-linked variants in associated genes impair cilia disassembly and that the STAGA complex collaborates with NF-κB signaling to confer transcriptional regulation of cilia disassembly. Notably, NF-κB signaling promotes cilia disassembly downstream of both canonical mitogenic disassembly stimuli as well as TNFα. Thus, these findings broaden our understanding of the mechanisms and functional significance of cilia disassembly while highlighting the power of microscopy-based CRISPR screens.

## Results

### Application of genome-wide, microscopy-based screening to cilia disassembly

Cilia disassembly can be readily induced by stimulating quiescent cultured cells with serum mitogens. In this paradigm, cilia are disassembled over several hours, which can be assessed via fluorescence microscopy of ciliary markers. To enable large-scale functional genomic analyses using this approach, we applied a microscopy-based pooled CRISPR screening platform that we recently developed (33). In this platform, cells are engineered to expressed fluorescent markers for features of interest – in this case, the ciliary GPCR HTR6 fused to three tandem copies of mNeonGreen (HTR6-NG) and the centriolar protein Centrin2 fused to miRFP670 – as well as a photoactivatable (PA) protein such as PA-mCherry (Fig. 1A). Following lentiviral transduction of an sgRNA library, the pool of mutant cells is subjected to automated microscopy. The screening process for each field of view consists of image acquisition, AI-based image analysis to define cells with a phenotype of interest, and targeted photoactivation of desired cells using a high-power 405 nm LED coupled to a digital micromirror device (Fig. 1A). After each imaging session, cells are dissociated and subject to fluorescence-activated cell sorting (FACS) based on the photoactivated fluorescence, followed by sgRNA sequencing in the recovered cell populations. For this screen, we used the RPE1 cell line, a diploid human cell line widely used to study cilia disassembly, and the Gattinara genome-wide sgRNA library (two sgRNAs per gene) (34). We confirmed that our transgene-labeled cell line formed cilia readily upon serum starvation and disassembled cilia after stimulation with serum (fetal bovine serum; FBS) (Fig. 1B-C). Following serum starvation to promote cilia formation and 30 h treatment with serum to induce disassembly, we photoactivated cells retaining versus lacking HTR6-NG-labeled cilia for a long versus short duration, respectively, leading to PA-High (ciliated) and PA-Low (non-ciliated) cell populations (Fig. 1A, D). After isolating these cell populations by FACS and sequencing of associated sgRNAs, we used the casTLE algorithm to assess enrichment/depletion of sgRNAs relative to the non-targeting control sgRNA population and thereby estimate a phenotypic effect size and *P* value for each gene (Table S1) (35).

**Figure 1.**
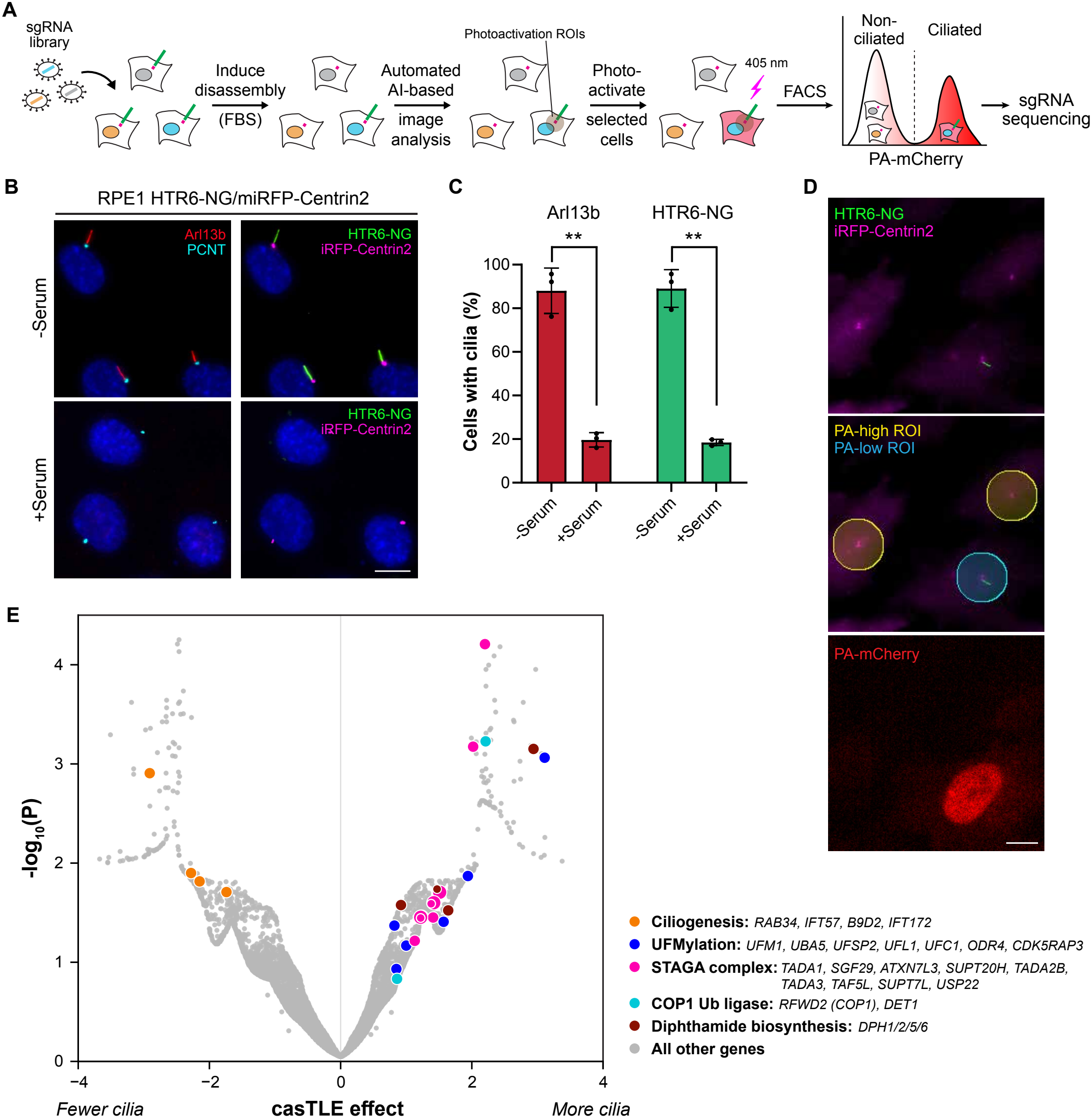
A genome-wide microscopy-based CRISPR screen for serum-induced cilia disassembly. **(A)** Overview of microscopy-based pooled CRISPR screening strategy in which serum-starved, ciliated cells are treated with serum mitogens (fetal bovine serum; FBS) to induce disassembly, followed by: 1) image acquisition and analysis to identify cells with aberrant retention of cilia, 2) definition of regions of interest (ROIs) for photoactivation based on ciliary phenotype, 3) targeted photoactivation of PA-mCherry, 4) FACS-based recovery of cells based on photoactivated fluorescence, and 5) sequencing of sgRNAs from sorted cell populations. **(B)** Immunofluorescence analysis of endogenous markers for cilia (Arl13b) and centrioles (Pericentrin; PCNT) in cells expressing HTR6-3xmNeonGreen (HTR6-NG) and miRFP670-Centrin2 to label cilia and centrioles, respectively. Serum-starved cells are shown before and after addition of serum for 30 h. Scale bar: 10 μm. **(C)** Quantification of ciliary and centriolar markers analyzed as in (B). Bars show means from 3 independent experiments (circles, N > 85 cells each). Asterisks denote P < 0.01. **(D)** Representative images from key steps of screening workflow including: acquired image of ciliary and centriolar markers; definition of ROIs for high versus low photoactivation, and resulting fluorescence after photoactivation of PA-mCherry. Scale bar: 10 μm. **(E)** Volcano plot of casTLE results from the genome-wide FBS disassembly screen (18,419 genes retained by the coverage filter). x axis, casTLE effect; y axis, −log_10_(P). Highlighted datapoints indicate high-scoring genes encoding components of pathways/complexes of interest (signed casTLE score > 2.5 and where the reported function of the gene product is specific to the pathway/complex in question). Additionally, four representative ciliogenesis genes are shown in orange.

Analysis of genome-wide screen results revealed that expected classes of ciliary regulators were successfully identified (Fig. 1E). For example, genes needed for cilium assembly were among the top-scoring genes with negative casTLE effect (fewer cilia, i.e. enriched in the PA-Low, non-ciliated population relative to the PA-High, ciliated population). Conversely, several genes encoding components of the diphthamide biosynthetic pathway, which we recently found to promote cilium disassembly (33), were top-scoring genes with positive casTLE effect (more cilia). Notably, in addition to recovery of expected hits, we also identified components of other pathways and protein complexes that were not previously linked to cilia disassembly (characterized in detail below; Fig. 1E). Of particular interest were three classes of hits associated with increased cilia retention: components of the STAGA complex, a conserved transcriptional coactivator that collaborates with select transcription factors to control gene expression (36, 37); members of the UFMylation pathway that conjugate the ubiquitin-like modification UFM1 to varied substrates, including ribosomes undergoing recycling at the ER (38); and subunits of the COP1/RFWD2 ubiquitin ligase complex that targets a range of transcription factors and other substrates for proteasomal degradation (39, 40). Notably, multiple genes from the same pathway/complex were often identified as top-scoring (Fig. 1E), supporting the performance of the screen and the functional significance of these hits (characterized further below).

To more broadly validate candidate hit genes, we conducted a secondary screen using a focused sgRNA library targeting 1917 genes of interest. Specifically, top-scoring hits from the genome-wide screen were included, as well additional genes of interest chosen for their links to cilia or to other top-scoring gene classes. Importantly, this library was designed with four sgRNAs per gene and distinct sgRNA protospacers, thus offering increased statistical power and independent testing of top-scoring genes from the genome-wide screen. Comparing this validation screen to the genome-wide screen, we found strong agreement for top-scoring genes, including regulators of ciliogenesis and of diphthamide biosynthesis (Fig. S1A). Overall, 251 genes scored highly for increased ciliation in both screens (signed casTLE >2.5 in the genome-wide screen and >10 in the validation screen), which we classify as hits (Table S1). Notably, many components of the UFMylation pathway, STAGA complex, and COP1 ubiquitin ligase were top hits with independent sgRNAs, supporting the high performance of our screens.

### Comparative CRISPR screening across disassembly stimuli

While multiple components of serum can promote cilia disassembly, LPA is reported to be a necessary and sufficient disassembly inducer via the LPAR1 GPCR (21, 22). Additionally, F2R (also known as PAR1) is a GPCR that promotes cilium disassembly when proteolytically activated by thrombin (18). We confirmed that LPA and thrombin both induce cilia disassembly in our RPE1 cell line used for screening (Fig. S1B). We therefore conducted additional microscopy-based CRISPR screens in which LPA or thrombin was used to induce cilia disassembly in combination with the validation sgRNA library described above (Table S1). Notably, many genes required for serum-induced disassembly were also hits in the LPA and thrombin screens, including components of the diphthamide biosynthetic pathway, UFMylation machinery, STAGA complex, and COP1 ubiquitin ligase (Fig. 2A-D). Within these groups (Fig. 2E), essentially all core components scored highly (omitting components with additional cellular functions that may confound interpretation) (36–40). Exceptions include the STAGA subunit gene *SUPT3H* and the terminal diphthamide pathway gene *DPH7* (Fig. 2D). In these cases, SUPT3H is known to be a subunit with minimal contribution to STAGA complex assembly or function (41), while the milder and distinct fitness profile of *DPH7* KO in the Cancer Dependency Map (DepMap) supports a different phenotype for this mutant than for other pathway members (42). These findings together provide further evidence of the performance of our screens: nearly all components of relative pathways/complexes are identified as hits, and rare non-hit components align with cases in which independent observations support a distinct or lesser functional role.

**Figure 2.**
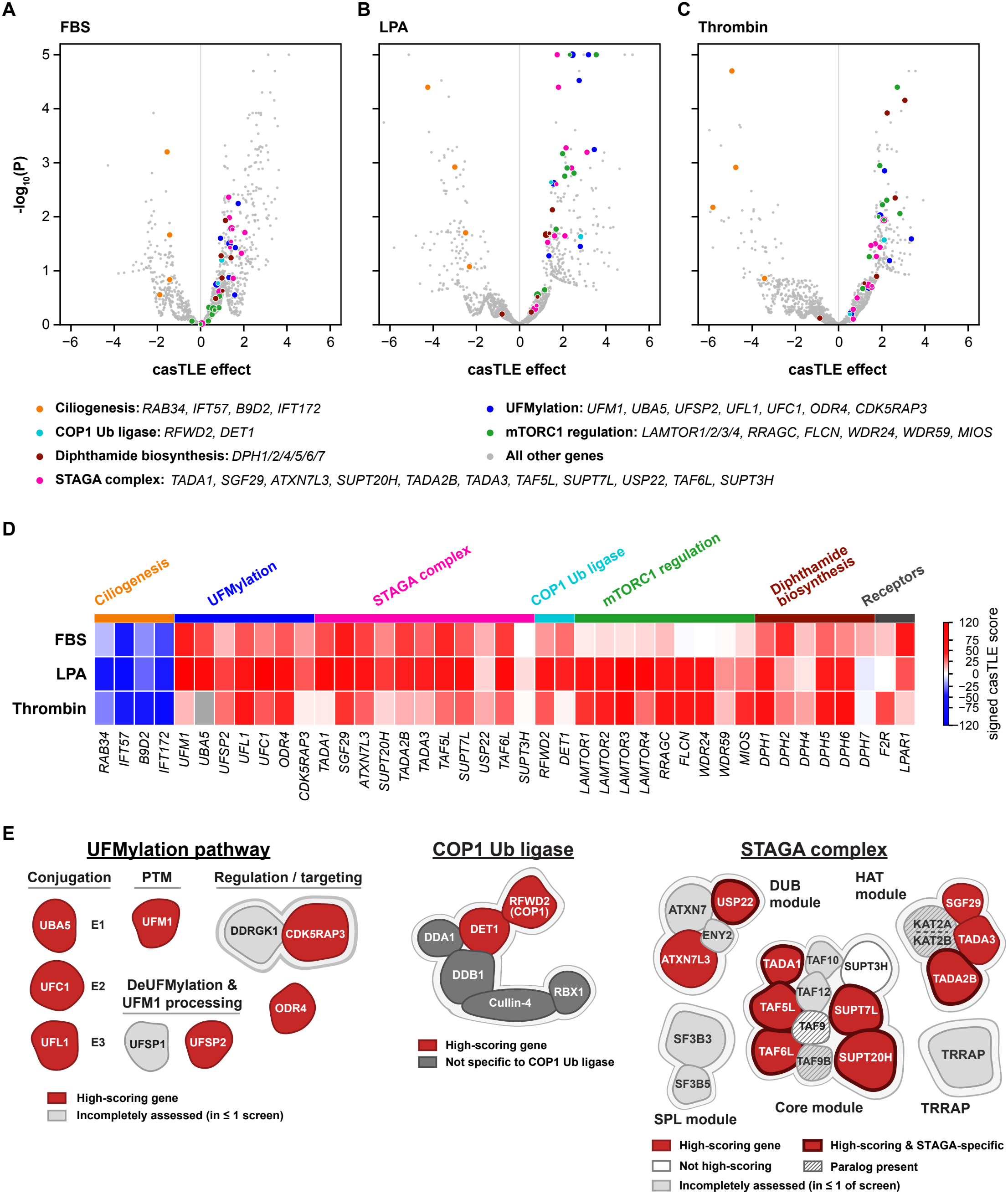
Integration of secondary screens across different cilia disassembly stimuli. **(A-C)** Volcano plots of gene-level casTLE results (after filtering of genes with low coverage) from the validation screens, one panel per stimulus: FBS (A; 1865 genes), LPA (B; 1793 genes), and thrombin (C; 1695 genes). For the pathways/complexes of interest shown in Fig. 1, highlighted datapoints indicate all genes that are present in the validation screens, specific to that pathway/complex, and retained by the coverage filter (note the gene symbol for *DPH4* is *DNAJC24*). Additionally, four representative ciliogenesis genes are shown in orange, and select genes encoding regulators of mTORC1 activity are shown in green (N=9: *LAMTOR1*, *LAMTOR2*, *LAMTOR3*, *LAMTOR4*, *RRAGC*, *FLCN*, *WDR24*, *WDR59*, *MIOS*). **(D)** Heatmap showing signed casTLE scores for 41 genes from each of the three validation screens (rows: FBS, LPA, Thrombin). Columns show genes grouped by pathway (as in A-C), as well as the stimulus-responsive receptors *F2R* (thrombin) and *LPAR1* (LPA). Color encodes the signed casTLE score on a blue-white-red diverging scale (gamma 0.90); blue indicates fewer cilia and red indicates more cilia. *UBA5* is masked by the coverage filter in the thrombin screen and therefore shown as gray; *DPH3* is absent from the map because it is masked in all three screens. **(E)** Illustration showing components of the UFMylation pathway (left), COP1 ubiquitin ligase complex (middle), and STAGA complex (right). Colors are used to indicate properties of components: high-scoring genes (signed casTLE score >10 in ≥ 2 validation screens) in red; non-high-scoring genes in white; incompletely assessed genes (present/retained in ≤ 1 of all screens) in light gray; and genes present in other ubiquitin ligase complexes in dark gray. Hatched lines denote components encoded by more than one paralogous gene with anticipated functional redundancy; dark red outline denotes high-scoring components of the STAGA complex that are not reported to have additional functions in other protein complexes. Note that the depiction of the STAGA complex illustrates organization of sub-modules but is not intended to denote the specific structural organization of subunits.

Although many top-scoring hits promote cilia disassembly across the three stimuli tested, we noted that select genes are instead stimulus-specific hits. In such cases, these differences often align with expectations or are biologically coherent, indicating mechanistic differences across different disassembly stimuli. For example, as expected, the gene for the LPAR1 receptor was a strong hit in the LPA screen but not the thrombin screen, while *F2R* scored highly in the thrombin screen but not the LPA screen (Fig. 2D and Table S1). Illustrating a broader class of genes with different results across stimuli, many regulators of amino acid-dependent mTORC1 signaling were hits in the LPA and thrombin screens but not in the FBS screen (Figs. 2A-D and S2A). These genes encode components of the Ragulator complex (LAMTOR1-4), the GATOR2 complex (WDR59, WDR24, MIOS), RagC, and FLCN. To further characterize the role of Ragulator-dependent mTORC1 activity in cilia disassembly, we analyzed *LAMTOR3* and *LAMTOR4* knockout cells. Across disassembly stimuli, we observed greater retention of cilia in LAMTOR mutant cells versus wildtype (Fig. S2B). The difference between mutant versus wildtype cells was larger following LPA or thrombin treatment than serum (52-58% versus 28-30% ciliated after LPA or thrombin, compared with 36-38% versus 20% after serum), consistent with preferential recovery of these genes as hits in the LPA and thrombin screens. Additionally, by analyzing the mTORC1 marker phospho-S6, we found that mTORC1 activity is significantly reduced in *LAMTOR3*/*4* mutant cells following stimulation with LPA or thrombin (as well as in serum-starved cells); however, mTORC1 activity is undiminished in serum-stimulated Ragulator-deficient cells (Fig. S2C). Thus, serum differs from LPA and thrombin in its ability to activate mTORC1 independently of the Ragulator complex (condition × cell line interaction P = 0.006), and the effect of Ragulator knockout on cilia disassembly is also numerically smallest for serum. Notably, excess mTORC1 signaling was previously found to induce cilia disassembly and can cause pathologic cilia loss in disorders such as focal cortical dysplasia (FCD) (18, 43, 44). Together, our results indicate that endogenous mTORC1 activity promotes cilia disassembly in response to some stimuli.

### Characterization of roles for UFMylation, COP1, and STAGA in cilia disassembly

To further evaluate the potential roles in cilia disassembly of the pathways identified in our screens, we generated and analyzed knockout cell lines for representative genes. Specifically, we used CRISPR to knock out the UFMylation genes *UFM1* and *UBA5*, the STAGA core subunit genes *TADA1* and *TAF12*, and the COP1 components *RFWD2* and *DET1* in a wildtype RPE1 background. We then assessed serum-induced cilia disassembly by comparing ciliation in serum-starved cells before and after stimulation with serum for 24 h. For each gene knockout, we observed significantly impaired cilia disassembly in response to serum (Fig. 3A-E). We confirmed that impaired disassembly following serum stimulation was not due to failure to re-enter the cell cycle, as EdU labeling of cells entering S phase showed no decrease in the KO cells (Fig. S3A). Additionally, ciliation was not notably changed in cycling (unstarved) cells, with the exception of slightly increased ciliation upon knockout of the COP1 subunits and TAF12 (Fig. S3B). We next tested cilia disassembly in these knockout cells in response to LPA and thrombin. Consistent with our screen results, cilia disassembly was also significantly reduced for these inducers of GPCR signaling (Fig. 3F-J). In these respects, the phenotypes for mutations in the UFMylation machinery, STAGA complex, COP1 ubiquitin ligase were largely similar. However, we did note some distinct phenotypes, including mildly increased ciliation prior to disassembly (i.e. in serum-starved cells) upon knockout of the UFMylation genes *UFM1* and *UBA5* (Fig. 3C). In *RFWD2* and *DET1* KO cells, the basal ciliation rate was similar to wildtype, but cilia length was increased, an alteration not seen for STAGA complex mutants (Fig. S3C). Thus, UFMylation, the STAGA complex, and COP1-mediated ubiquitination cause shared defects in cilia disassembly, with variation in other ciliary phenotypes that suggests distinct functional contributions for these gene sets.

**Figure 3.**
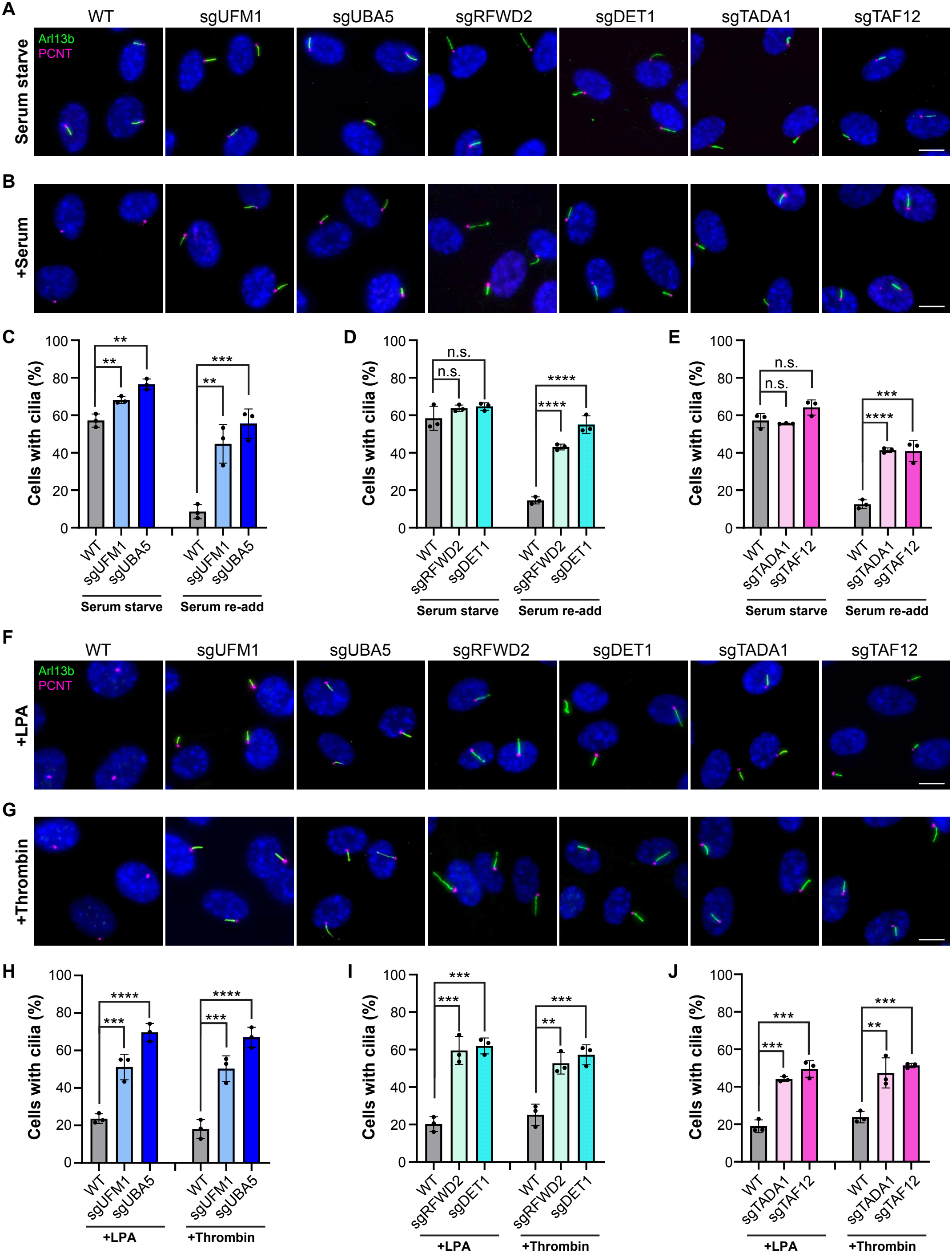
Characterization of roles for UFMylation, COP1 ubiquitin ligase, and STAGA complex in cilia disassembly. **(A-B)** Immunofluorescence analysis of markers for cilia (Arl13b) and centrioles (Pericentrin; PCNT) in wildtype RPE1 cells and cells transduced with the indicated CRISPR sgRNAs. (A) shows cells after 48 h serum starvation; (B) shows cells subjected to 48 h serum starvation and then re-addition of serum for 24 h. Scale bars: 10 μm. **(C-E)** Quantification of ciliation analyzed as in (A-B) for sgRNAs targeting UFMylation components (C), the COP1 ubiquitin ligase (D), or the STAGA complex (E). Bars show means from 3 independent experiments (circles, N > 75 cells each). Asterisks denote significance (**, P < 0.01; ***, P < 0.001; ****, P < 0.0001; n.s., not significant). **(F-G)** Immunofluorescence analysis of markers for cilia and centrioles in RPE1 cells as in (A-B). Cells were subjected to 48 h serum starvation and then addition of 15 µM LPA (F) or 10 U/ml thrombin (G) for 24 h. Scale bars: 10 μm. **(H-J)** Quantification of ciliation analyzed as in (F-G) for sgRNA targeting UFMylation components (H), the COP1 ubiquitin ligase (I), or the STAGA complex (J). Bars show means from 3 independent experiments (circles, N > 90 cells each). Asterisks denote significance, as in C-E.

### Functional analysis of TADA1-mediated induction of HEF1/NEDD9

Having validated several novel cilia disassembly mediators, we next sought to understand how the STAGA complex, a transcriptional regulator, promotes cilia disassembly. To this end, we carried out an RNA-Seq analysis to assess how wildtype RPE1 cells versus cells lacking the core STAGA subunit *TADA1* differ in their response to serum stimulation from quiescence. While many genes were induced or repressed in response to serum stimulation (sampled at 0, 2, 10, and 24 h), with the strongest inductions occurring at 2 h, knockout of *TADA1* affected specific aspects of the transcriptional response (Table S2). In particular, among genes showing greater than two-fold expression changes in wildtype cells, the effects of TADA1 loss were concentrated among genes induced at the 2 h timepoint (Fig. S4A and Table S3). At this early timepoint, 35.4% of >2-fold induced genes showed altered expression in *TADA1* mutant cells, with 152 of 164 of these genes exhibiting blunted induction (median 48% reduction in fold-induction; Fig. S4B). Analysis of genes with reduced serum induction at 2 h, ranked by the genotype × time interaction statistic, revealed a significant association with target genes of the STAGA subunit ATXN7L3 in the Gene Transcription Regulation Database (GTRD) (45) (rank 1 of 426 gene sets tested; normalized enrichment score [NES] = −2.10, FDR = 2.3e-14; Fig. S4C and Table S4A). Together, these data are consistent with impaired STAGA coactivator function and reveal blunting of the early transcriptional response to serum stimulation.

To assess how altered gene expression in *TADA1* knockout cells might contribute to defective cilia disassembly, we examined the 248 genes with significantly reduced serum response at 2 h in knockout cells and found *HEF1*/*NEDD9*, an established key regulator of cilia disassembly that activates Aurora A (12, 46), among them (interaction log_2_[fold-change] = −1.31, false discovery rate [FDR] = 1.0e-07; fold-induction reduced by 60%; Figs. 4A-B and S4D and Table S5A). *NEDD9* was the only gene annotated to cilium disassembly to show a significant interaction (0 of 12 other testable genes with GO:0061523 or GO:0060404), and thus we sought to further investigate the role of TADA1-mediated *HEF1*/*NEDD9* induction in cilia disassembly.

**Figure 4.**
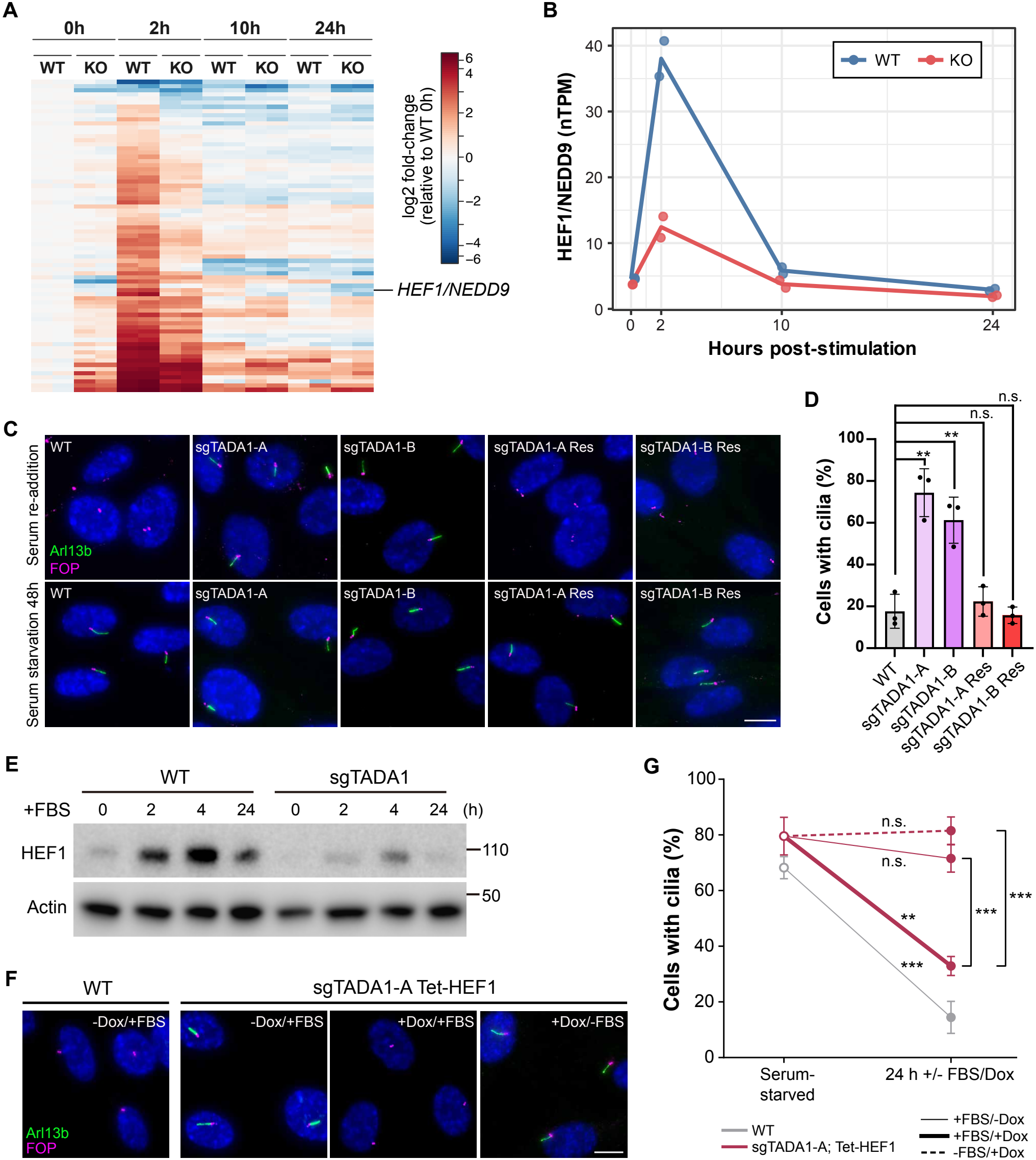
STAGA is required for serum-stimulated induction of HEF1/NEDD9. **(A)** Heatmap of the 75 genes with the largest-magnitude genotype × 2 h interaction among the 297 genes with a significant genotype × 2 h interaction (BH-adjusted P < 0.05), across all 16 samples ordered by timepoint and, within each timepoint, by genotype. Color shows log_2_ fold-change relative to the mean of the wildtype quiescent (0 h) samples. Rows are hierarchically clustered, and an arrow marks HEF1/NEDD9. **(B)** Normalized *HEF1*/*NEDD9* expression (normalized transcripts per million; nTPM) across the serum stimulation time-course in wildtype (blue) and *TADA1* knockout (red) cells. Points are individual replicates and lines join group means. **(C)** Immunofluorescent analysis of cilia (marked by Arl13b) and centrioles (marked by FOP) in serum-starved RPE1 cells or in cells stimulated with serum for 24 h. Ciliation was assessed in wildtype cells, two clonal *TADA1* KO lines, and the KO lines rescued by expression of *TADA1* transgene (Res). Scale bar: 10 μm. **(D)** Quantification of ciliation in serum-stimulated RPE1 cells analyzed as in (C). Bars show means from 3 independent experiments (circles, N > 85 cells each). Asterisks denote significance (**, P < 0.01, n.s., not significant). **(E)** Immunoblot analysis of HEF1/NEDD9 and actin in serum-starved RPE1 cells (wildtype or sgTADA1-A) following serum stimulation for the indicated times. One of three representative experiments. **(F)** Immunofluorescent analysis of cilia (marked by Arl13b) and centrioles (marked by FOP) in serum-starved RPE1 cells and following 24 h in the presence or absence of 1 μg/ml doxycycline (Dox) and/or 10% FBS. Cell lines analyzed include wildtype RPE1 cells and *TADA1* KO clone A cells stably transduced with a doxycycline-inducible *HEF1* transgene (Tet-HEF1), as indicated. Scale bar: 10 μm. **(G)** Quantification of ciliation, analyzed as in (F). Circles show means from 3 independent experiments (N > 65 cells each). Asterisks adjacent to lines denote significant differences in response to treatment; asterisks adjacent to brackets denote significant differences between treatments (**, P < 0.01; ***, P < 0.001; n.s., not significant).

We first validated our *TADA1* knockout cells by isolating two clonal lines and demonstrating that defective cilia disassembly is observed in these cells (Fig. 4C-D). We further observed that impaired cilia disassembly is rescued by re-expression of an sgRNA-resistant *TADA1* transgene (Fig. 4C-D). In wildtype cells, cilia disassembly occurred progressively over 24 h; in *TADA1* KO cells, much less disassembly was observed, with modest residual disassembly becoming significant from 12 h onward (Fig. S4E). We then assessed HEF1 induction by western blot and confirmed that HEF1 protein is induced 2-4 h after serum stimulation of quiescent wildtype RPE1 cells (Fig. 4E). Consistent with our RNA-Seq data, this increase in HEF1 is strongly attenuated in *TADA1* KO cells, and a similar reduction was also seen for phosphorylated Aurora A (Figs. 4E and S4F). Furthermore, TADA1-dependent induction of HEF1 is not restricted to serum stimulation but is shared across other disassembly-inducing stimuli, including LPA and thrombin (Fig. S4G).

To evaluate the functional significance of STAGA-mediated HEF1 induction during cilia disassembly, we next tested whether the defective disassembly caused by *TADA1* knockout could be rescued by an independently inducible *HEF1* transgene. We therefore stably introduced doxycycline (Dox)-inducible *HEF1* (Tet-Flag-HEF1) into *TADA1* KO RPE1 cells and assessed serum-induced disassembly. In the absence of transgene expression, cilia disassembly was impaired as in parental *TADA1* KO cells. Strikingly, addition of Dox to induce the *HEF1* transgene significantly restored serum-induced cilia disassembly to *TADA1* KO cells (Fig. 4F-G). We further noted that *HEF1* induction in the absence of serum did not cause disassembly, indicating that it is necessary but not sufficient for cilia loss (Fig. 4F-G). Thus, STAGA-mediated induction of HEF1 is a key transcriptional target for cilia disassembly.

### STAGA-dependent NF-κB signaling in cilia disassembly

Because STAGA is a transcriptional coactivator that acts together with select transcription factors (47–49), we next investigated which transcription factor(s) might collaborate with STAGA to promote cilia disassembly. Inspecting a heatmap of the genes most strongly affected by TADA1 loss (Fig. S4D and Table S5A), we noted blunted induction at 2 h for many canonical NF-κB target genes, including *CXCL2*, *TNFAIP3*, *NFKBIA*, *TRAF1*, and *IL6*, in addition to *HEF1*/*NEDD9* (50, 51). To evaluate more systematically which transcriptional programs account for the reduced induction at 2 h, we analyzed large-scale datasets annotating transcription factor targets (see Methods). Because the GTRD dataset used above lacks many important transcription factors (e.g. JUN, FOS, MYC, TP53, RELA), we analyzed additional collections based on promoter sequence motifs (TFT Legacy annotations in MSigDB) (52) and ChIP occupancy (ChEA3 ReMap) (53). Notably, these methodologically independent annotations both revealed a strong association with NF-κB target genes. Ranking all genes by the genotype × 2 h interaction, NF-κB motif sets in TFT Legacy were the most strongly affected of 219 motif sets with significant loss of induction (five of the top ten were variants of the NF-κB motif, including: NFKAPPAB65_01 [p65/RELA], normalized enrichment score [NES] = −2.20, FDR = 1.0e-07; Fig. 5A and Table S4B). Additionally, RELA targets defined by ChIP occupancy (ChEA3 ReMap) showed a 43% decrease in median fold-induction at 2 h (from 4.2-fold in wildtype to 2.4-fold in knockout). To isolate transcription factor-specific effects and account for differences in wildtype induction, we carried out regression analyses across 227 tested ChEA3 ReMap target sets and found that RELA ranked among the strongest: RELA-bound genes lost 27% more of their fold-induction than induced genes not bound by RELA (95% confidence interval [CI] 16–36%, q = 1.3e-03; Fig. 5B and Table S4C). Importantly, this blunting is specific to NF-κB relative to the core mitogenic response: NF-κB target genes not bound by mitogenic factors show a 2.9-fold greater loss of fold-induction than the median serum-induced gene, whereas targets of other mitogenic transcription factors (SRF, ELK1, ELK4, EGR1, MYC and E2F1) do not (P = 6.3e-04 versus SRF targets, Mann–Whitney) (Fig. S5A and Table S5B-C). Together with the EdU analysis above, these data indicate that the STAGA complex is not needed for the general response to serum mitogens but more specifically contributes to cilia disassembly. We further noted that *NEDD9* itself is an apparent NF-κB target gene, as it is bound by RELA and NFKB2 in the ChEA3 dataset and carries no detectable peak for any of the mitogenic factors examined (SRF, ELK1, ELK4, EGR1, MYC, E2F1) (53). Thus, *NEDD9* falls in the NF-κB (non-mitogenic) target set that accounts for the excess blunting described above (Tables S2 and S5B-C).

**Figure 5.**
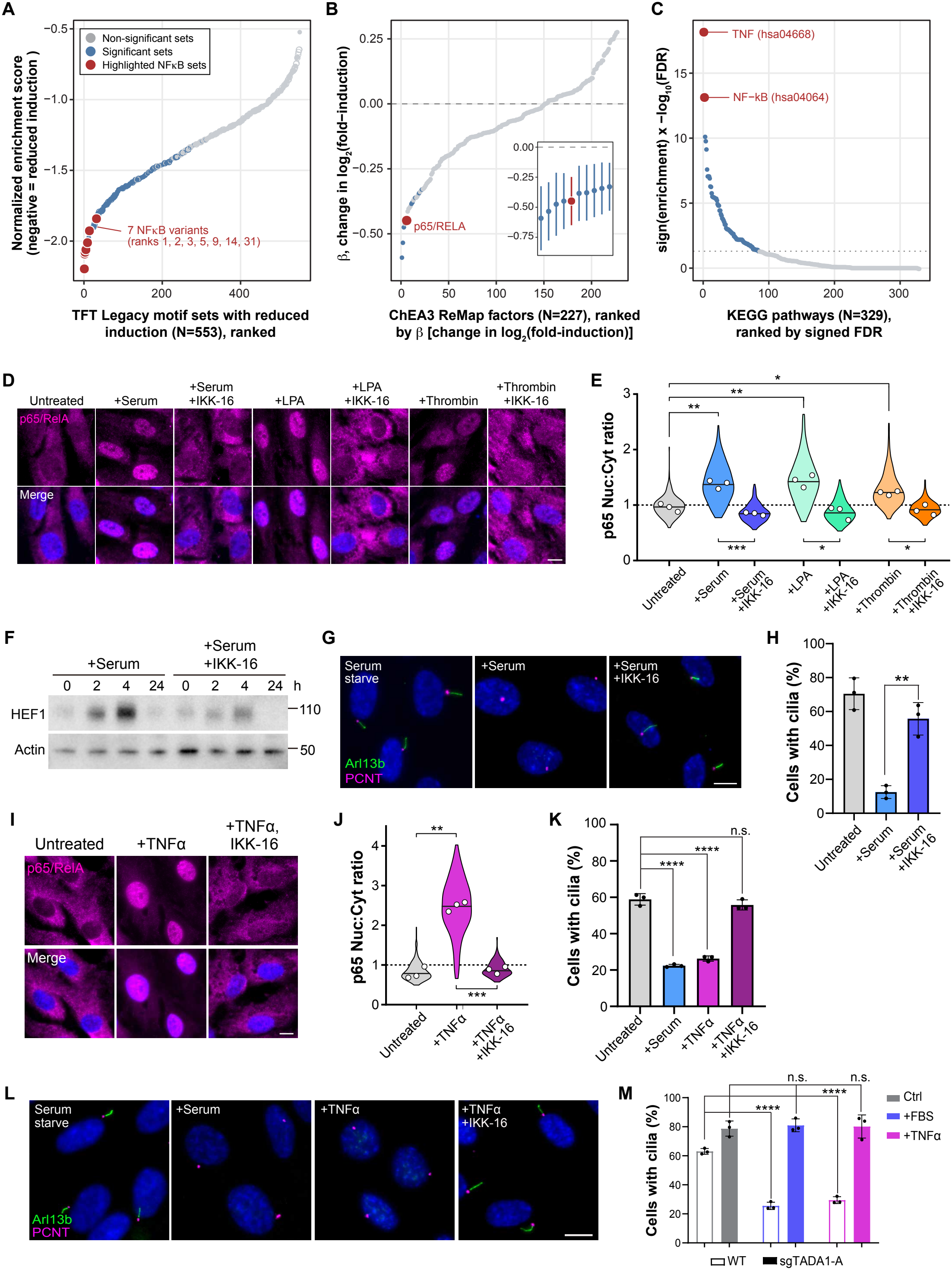
Diverse stimuli drive STAGA-mediated cilia disassembly via NF-κB signaling. **(A)** Gene set enrichment analysis (GSEA) of TFT_Legacy motif-predicted target sets. Genes were ordered by the difference in their 2 h serum response between *TADA1* KO and wildtype cells (DESeq2 Wald statistic for the 2 h interaction), and each set was scored for concentration of its members toward the reduced-response end of this list (negative normalized enrichment score; NES). Sets with negative NES are shown, ordered by NES; NF-κB motif sets are labeled red (several are alternative matrices for the same motif); other significant sets are shown in blue; non-significant sets are gray. Open symbols show motifs not attributed to a specific factor in MSigDB. **(B)** All testable ChEA3 ReMap factors (227 transcription factors and other transcriptional regulators; targets defined by ChIP-seq occupancy) are shown, ordered by β. β is the difference in the 2 h interaction (knockout minus wildtype log_2_ fold-induction) between a factor’s targets and other serum-induced genes at matched wildtype induction; negative β indicates that the factor’s targets lose more induction in *TADA1* KO cells. Red, p65/RELA; blue, other factors with FDR < 0.05 (all with β < 0); gray, not significant. The inset magnifies the 10 significant factors and shows 95% confidence intervals. **(C)** All 329 KEGG pathways tested for over-representation among the 248 genes with reduced induction in *TADA1* KO cells at 2 h, ordered by signed significance: −log₁₀(FDR) [positive for pathways with fold enrichment ≥ 1 and negative otherwise]. Red, TNF signaling (hsa04668) and NF-κB signaling (hsa04064); blue, other pathways with FDR < 0.05; gray, not significant. Dotted line, FDR = 0.05. **(D)** Immunofluorescent staining of p65/RelA in serum-starved wildtype RPE1 cells after treatment with 10% FBS, 15 µM LPA, or 10 U/ml thrombin (2 h for FBS and LPA; 1 h for thrombin) in the presence or absence of IκB kinase inhibitor IKK-16 (10 µM). Scale bar: 10 μm. **(E)** Quantification of nuclear (Nuc) to cytoplasmic (Cyt) intensity ratio of p65, analyzed as in (D). Circles show median ratios from 3 independent experiments; violins show distribution of nuclear-to-cytoplasmic ratio across all cells analyzed (N > 270), with line indicating median. Asterisks denote significant differences in median ratio (*, P < 0.05; **, P < 0.01; ***, P < 0.001). **(F)** Immunoblot analysis of HEF1/NEDD9 and actin in serum-starved wildtype RPE1 cells following serum stimulation for the indicated times in the presence or absence of 10 µM IKK-16. One of three representative experiments. Asterisks denote significance (**, P < 0.01). **(G)** Immunofluorescent analysis of cilia (marked by Arl13b) and centrioles (marked by PCNT) in serum-starved RPE1 cells or in cells stimulated with serum for 24 h in the presence or absence of 10 µM IKK-16. Scale bar: 10 μm. **(H)** Quantification of ciliation analyzed as in (G). Bars show means from 3 independent experiments (circles, N > 90 cells each). Asterisks denote P < 0.01. **(I)** Immunofluorescent staining of p65/RelA in serum-starved wildtype RPE1 cells after treatment with 10 ng/ml TNFα for 14 h in the presence or absence of 10 µM IKK-16. Scale bar: 10 μm. **(J)** Quantification of nuclear-to-cytoplasmic ratio of p65 from (I). Circles show median ratios from 3 independent experiments; violins show distribution of ratio across all cells analyzed (N > 240), with line indicating median. Asterisks denote significance as in (E). **(K)** Quantification of ciliation in serum-starved wildtype RPE1 cells following treatment for 14 h with 10% FBS or 10 ng/ml TNFα in the presence or absence of 10 µM IKK-16. Bars show means from 3 independent experiments (circles, N > 90 cells each). Asterisks denote significance (****, P < 0.0001; n.s., not significant). **(L)** Immunofluorescent analysis of cilia (Arl13b) and centrioles (PCNT) in RPE1 cells treated as in (K). Scale bar: 10 μm. **(M)** Quantification of ciliation in serum-starved wildtype and *TADA1* knockout RPE1 cells following treatment for 14 h with 10% FBS or 10 ng/ml TNFα. Bars show means from 3 independent experiments (circles, N > 80 cells each). Asterisks denote significance, as in (K).

We further noted that genes exhibiting reduced induction at 2 h in *TADA1* KO cells are not only strongly associated with NF-κB ChIP targets and promoter motifs but also with NF-κB functional annotations. Specifically, among 329 KEGG pathways tested, the overlapping NF-κB and TNF signaling modules (54) were the most significantly enriched for genes exhibiting reduced induction at 2 h in *TADA1* KO cells (TNF signaling [hsa04668], 13.0-fold, FDR = 7.0e-19; NF-κB signaling [hsa04064], 13.6-fold, FDR = 7.4e-14; Fig. 5C and Table S4D). Thus, STAGA-dependent *HEF1*/*NEDD9* induction likely occurs as part of an NF-κB transcriptional program induced by serum, a model we tested further below.

Because multiple analyses nominate NF-κB as a key partner of STAGA in cilia disassembly, we next sought to test for a functional contribution of NF-κB signaling to cilia disassembly. We first examined whether the pathway becomes activated during cilia disassembly, which can be assessed via nuclear translocation of the key NF-κB effector p65/RELA. While p65 was primary cytoplasmic in quiescent RPE1 cells, we observed robust nuclear accumulation following treatment with serum, LPA, or thrombin (Fig. 5D-E). These findings are also consistent with prior reports of NF-κB activation by serum, LPA, and thrombin (55–59). To assess the functional role of NF-κB signaling, we treated cells with IKK-16, an inhibitor of IκB kinase (IKK) that blocks NF-κB signaling output (60). As expected, IKK-16 strongly inhibited nuclear translocation of p65 in response to the disassembly stimuli tested above (Fig. 5D-E). Consistent with the predicted role of NF-κB in *HEF1* induction, IKK-16 also blocked expression of HEF1 following serum stimulation (Fig. 5F). Most notably, serum-induced cilia disassembly was also significantly inhibited by IKK-16, indicating that NF-κB activation not only occurs during disassembly but is required for disassembly (Fig. 5G-H).

We next considered how GPCR-based initiation of cilia disassembly may be linked to NF-κB activation and *HEF*1 induction. We recently found that serum, LPA, and thrombin induce cilia disassembly via SARM1-mediated production of cyclic-ADP-ribose, which in turn triggers calcium signaling via Ryanodine Receptors (18). Given that calcium signaling was previously found to promote NF-κB activation following stimulation by serum or LPA (55, 57), we reasoned that SARM1-mediated calcium signaling may be required for NF-κB activation and *HEF1* induction. Consistent with this prediction, the SARM1 inhibitor DSRM-3716 blocked serum-induced NF-κB activation, as assessed by nuclear translocation of p65 (Fig. S5B). Additionally, SARM1 inhibition also blocked induction of HEF1 in response to serum (Fig. S5C). Together, these findings link the STAGA- and NF-κB-mediated cilia disassembly mechanism identified here to the SARM1-triggered calcium signaling events defined previously.

### TNFα, a canonical NF-κB activator, promotes cilia disassembly

Given the role of NF-κB signaling in cilia disassembly in response to serum, LPA, and thrombin, we next considered whether other established triggers of NF-κB signaling can also stimulate cilia disassembly. TNFα (tumor necrosis factor α) is an inflammatory signaling molecule that signals through the TNF receptor and is one of the best studied inducers of NF-κB signaling (61). As for LPA, thrombin, and FBS, we observed robust nuclear accumulation of p65 in RPE1 cells following treatment with 10 ng/ml TNFα, and this relocalization was blocked by IKK-16 (Fig. 5I-J). Notably, stimulation of serum-starved cells with TNFα for 14 h caused marked disassembly of cilia, and this disassembly was NF-κB-dependent as it was fully inhibited by IKK-16 (Fig. 5K-L). This disassembly is not an indirect consequence of cell cycle progression, as EdU labeling confirmed that TNFα did not strongly stimulate entry into S phase (Fig. S5D). Additionally, when cell cycle progression was blocked by addition of the CDK4/6 inhibitor palbociclib, TNFα retained its significant cilia disassembly activity (Fig. S5D). TNFα-induced cilia loss was blocked in *TADA1* KO cells, consistent with the key role of the STAGA complex in NF-κB-mediated disassembly (Fig. 5M). Lastly, TNFα also promoted cilia disassembly in NIH-3T3 mouse fibroblasts (Fig. S5E), indicating that this response is shared beyond RPE1 cells.

### Microcephaly-causing mutations in disassembly mediators cause cilia disassembly defects

While our understanding of the physiologic and disease roles of cilia disassembly remains limited, in several cases defective cilia disassembly has been linked to neurodevelopmental conditions including microcephaly (3, 30–32, 62). Notably, variants in UFMylation pathway genes, including *UFM1*, *UBA5*, *UFC1*, and *UFSP2*, are all linked to disorders featuring seizures and microcephaly (63–66). Additionally, mutation of *DET1*, encoding a COP1 ubiquitin ligase component, has been linked to human microcephaly and to neurological defects in mouse (67). We therefore sought to assess whether patient-derived variants in these genes cause defects in cilia disassembly, focusing on UFM1-R81C and DET1-R26W as representative mutations in these pathways (63, 67). The UFM1-R81C mutation alters the penultimate residue of UFM1 (after processing of the precursor form) and was previously shown to reduce association with and activation by the E1 enzyme UBA5 (63). To functionally evaluate UFM1-R81C, we first generated clonal *UFM1* knockout cells and confirmed robust rescue of defective cilia disassembly upon re-introduction of a wildtype Myc-UFM1 transgene (Fig. 6A-C). By contrast, disassembly remained significantly impaired in knockout cells expressing a Myc-UFM1-R81C transgene (Fig. 6A-C).

**Figure 6.**
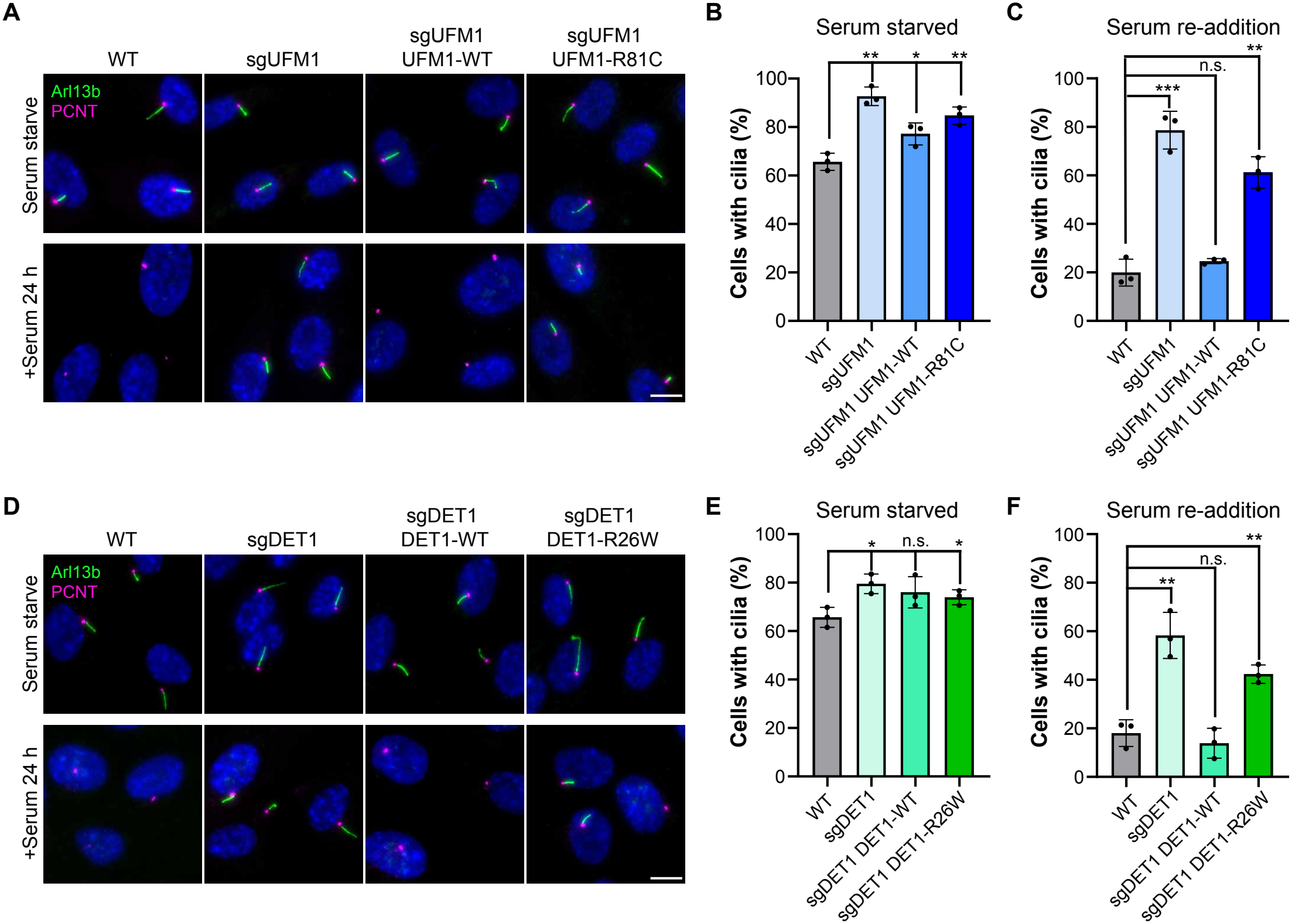
Microcephaly-linked variants in *UFM1* and *DET1* cause cilia disassembly defects. **(A)** Immunofluorescent analysis of cilia (marked by Arl13b) and centrioles (marked by PCNT) in serum-starved RPE1 cells before and after addition of serum for 24 h. Ciliation was assessed in wildtype (WT) cells, *UFM1* knockout cells, or *UFM1* knockout cells stably expressing Myc-UFM1 (wildtype or R81C). Scale bar: 10 μm. **(B-C)** Quantification of ciliation analyzed as in (A). Bars show means from 3 independent experiments (circles, N > 65 cells each). Asterisks denote significance (*, P < 0.05; **, P < 0.01; ***, P < 0.001; n.s., not significant). **(D)** Immunofluorescent analysis of cilia, as in (A), in serum-starved RPE1 cells before and after addition of serum for 24 h. Ciliation was assessed in wildtype cells, *DET1* knockout cells, or *DET1* knockout cells stably expressing Myc-DET1 (wildtype or R26W). Scale bar: 10 μm. **(E-F)** Quantification of ciliation analyzed as in (D). Bars show means from 3 independent experiments (circles, N > 75 cells each). Asterisks denote significance as in B-C.

We next analyzed the effects of DET1-R26W, a mutation linked to neurodevelopmental defects that was found to impair DET1 association with DDB1 and incorporation into the COP1 ubiquitin ligase complex (67). As expected, we observed defective cilia disassembly in *DET1* knockout cells that was restored by a Myc-DET1 transgene (Fig. 6D-F). As for UFM1-R81C, the patient variant DET1-R26W was functionally impaired relative to wildtype DET1 (Fig. 6D-F). Because we previously observed increased cilia length upon loss of COP1 ubiquitin ligase function, we also analyzed cilia length in these cell lines. We observed that wildtype DET1 rescued the increased cilia length observed in *DET1* knockout cells. Median ciliary length for the DET1-R26W mutant was intermediate between knockout and wildtype rescue but differed significantly from neither (Fig. S6A). These results further validate the role of DET1 in ciliary length control but do not resolve whether DET1-R26W retains partial function with respect to length regulation. Lastly, we noted comparable expression levels of Myc-UFM1-81C and Myc-DET1-R26W relative to their wildtype counterparts, indicating that associated functional defects are not due to reduced expression (Fig. S6B-C). Together, these analyses indicate that microcephaly-linked mutations in UFM1 and DET1 impair cilia disassembly and may contribute to disease pathogenesis.

## Discussion

Here we use microscopy-based CRISPR screening to systematically identify genes needed for disassembly of primary cilia, including the COP1 ubiquitin ligase, UFMylation pathway, STAGA transcriptional coactivator complex, and mTORC1 regulators. Mechanistically, we characterize a STAGA-dependent gene expression program that enables on-demand production of the key disassembly mediator HEF1. We further define the central role of NF-κB signaling as a driver of this transcriptional response, which is activated by multiple upstream disassembly stimuli. These stimuli include both known disassembly cues as well as TNFα, a canonical activator of NF-κB signaling with key roles in inflammation and cancer. Lastly, for the UFMylation pathway and COP1 ubiquitin ligase, we find that microcephaly-causing variants in *UFM1* and *DET1* impair cilia disassembly, indicating that altered cilia dynamics may occur in these disorders and may have pathologic impacts.

While much has been learned about ciliogenesis, comparatively little is known about cilia disassembly. A pioneering study on disassembly identified Aurora A kinase as a key mediator that is activated by HEF1 (12). HEF1 protein levels were also found to increase in response to serum stimulation by an unknown mechanism. Subsequent studies have identified other kinases (e.g. NEK2, PLK1, AKT, PIK3CA) and second messengers (calcium, cADPR) that play important roles in cilia disassembly, thus highlighting a variety of post-translational regulatory mechanisms governing this process (3, 13, 18, 21, 23, 68). However, the rapid signaling enabled by such kinases and second messengers is not reflected in the timing of cilia disassembly, which often takes hours after an appropriate stimulus is introduced and also exhibits significant variability within a cell population (12, 16, 19). Here, we establish that gene expression driven by NF-κB signaling and the STAGA complex is critical for cilia disassembly. This transcriptional contribution may explain the gradual kinetics of disassembly. Similarly, variation in gene expression and in cell state may underlie heterogeneous responses to disassembly stimuli – a possibility that merits further study. We find that *HEF1* is a key output of this transcriptional program, as *HEF1* induction was able to rescue defective disassembly in STAGA knockout cells. However, other target genes and factors may also be needed because *HEF1* expression was not sufficient to cause disassembly in the absence of serum. Thus, NF-κB-mediated gene expression may be one GPCR output that promotes disassembly, while other targets of these receptors likely also contribute (Fig. S5F).

Alongside NF-κB and the STAGA complex, our screens highlight important roles in cilia disassembly for mTORC1 signaling, the UFMylation pathway, and the COP1 ubiquitin ligase. In the case of UFMylation, this post-translational modification plays key roles in ribosome recycling at the ER (38) and was recently found to also affect splicing of cilia-associated genes (69). Additionally, while RPL26 is a key UFMylation target, the key ciliary protein IFT88 is also reported to be regulated by UFMylation (70). Further work will therefore be needed to clarify the target(s) and mechanism by which UFMylation regulates cilia disassembly. Similarly, the precise role of COP1 in disassembly remains unclear, although it is noteworthy that a recent interactome analysis of COP1 identified many ciliary and centrosomal proteins (71).

Cilia disassembly occurs across diverse physiologic conditions. Many of the hits identified by our screens were found to promote cilia disassembly for multiple stimuli, suggesting that they contribute broadly to regulation of cilia dynamics. However, cilia disassemble by distinct mechanisms in different circumstances, such as in differentiation of cerebellar granule neurons (72, 73). Extending the screening approaches developed here to other biological contexts may therefore help clarify shared versus context-specific mechanisms of cilia disassembly. Additionally, our study illustrates how better understanding of disassembly mechanisms, such as the role of NF-κB signaling, can reveal new cues that induce cilia disassembly, exemplified by TNFα. Given the central roles of TNFα and NF-κB signaling in inflammation (61, 74), it will be valuable to test if cilia disassembly occurs in processes such as infection and wound healing. Similarly, because cilia loss is prevalent in cancer (3, 24), the possibility that NF-κB promotes cilia disassembly during tumorigenesis merits further study.

In recent years, defective regulation of cilia disassembly has been linked to a growing range of disease conditions (3). Excess disassembly driven by elevated mTORC1 signaling occurs in FCD and may contribute to pathogenesis in this neurological disorder (43, 44). We report here that knockouts that impair mTORC1 activity lead to defective cilia disassembly. These findings strengthen the connection between mTORC1 and cilia dynamics and reveal potential targets that could mitigate aberrant disassembly in FCD. Conversely, several studies have linked impaired cilia disassembly in radial glial progenitors to microcephaly, a distinct developmental brain disorder (30–32). Microcephaly is not only associated with known cilia disassembly regulators but is also a characteristic feature of disorders caused by variants in *DET1* and in several UFMylation pathway genes (38, 67). We find here that DET1-R26W and UFM1-R81C both fail to support cilia disassembly. Thus, our study expands the scope of microcephaly conditions in which defective cilia disassembly may contribute to impaired brain development.

Taken together, our findings provide new mechanistic insights into cilia disassembly, broaden our understanding of the stimuli that promote cilia disassembly, and highlight potential roles of cilia disassembly in disease. Our study identified several cilia disassembly regulators with no previously known link to this process, illustrating the value of the microscopy-based CRISPR screening platform used here. Further application of CRISPR screening to imaging-defined phenotypes may therefore offer a valuable means to understand diverse cellular processes and disease states.

## Acknowledgments

The authors acknowledge A. MacDonald for assistance with Nikon Elements software; K. Miller-Jensen for helpful discussions; F. Wencker, K. Nelson, and the Yale Science Hill Flow Cytometry facility; the Yale Center for Genome Analysis for sgRNA sequencing and RNA-Seq services; and funding from the National Institutes of Health (R35GM137965, R01NS146115 to D.K.B. and S10OD030363 to the Yale Center for Genome Analysis).

## Author contributions

J.S., Q.M., and D.K.B. conceived the project. J.S. and Q.M. carried out CRISPR screening; J.S., Q.M., T.S., and D.S. conducted additional analyses based on screen hits. D.K.B. supervised the project. J.S., Q.M., and D.K.B. wrote the manuscript with input from all authors.

## Declaration of interests

D.K.B. is an inventor on US patent application 18/935,000 filed by Yale University related to cilia-associated disease. The authors declare no other competing interests.

## AI disclosure statement

During the preparation of this work, the authors used Claude and Claude Science (Anthropic) to assist in developing code for analysis and plotting of sgRNA screen and RNA-Seq data. After using these tools, the authors reviewed all materials and take full responsibility for the article contents.

## Supporting Information

### Materials and methods

#### Cell culture

RPE1-hTERT (RPE1) and HEK-293T cells were obtained from ATCC; NIH-3T3 FlpIn cells were provided by D. Mick (Saarland University). All cell lines were grown in a humified 37°C incubator with 5% CO2 and were routinely checked for mycoplasma contamination using MycoAlert Plus detection kit (Lonza). NIH-3T3 and HEK-293T cells were grown in DMEM high-glucose medium (Gibco) supplemented with 10% fetal bovine serum (FBS; HyClone), 100 units/mL Penicillin (Gibco), 100 mg/mL Streptomycin (Gibco), 2 mM glutamine (Gibco) and 1 mM sodium pyruvate (Gibco). RPE1 cells were grown in DMEM/F12 medium (Gibco) supplemented with 10% FBS (Gemini Bio), 100 units/mL Penicillin (Gibco), 100 mg/mL Streptomycin (Gibco), and 2 mM glutamine (Gibco). To induce ciliogenesis, RPE1 cells were serum-starved in medium containing 0.2% FBS for 48 h, and NIH-3T3 cells were serum-starved in medium containing 0.5% FBS for 24 h. Where indicated, cells were treated with LPA (15 µM, Sigma-Aldrich), thrombin (10 U/ml, Sigma-Aldrich), TNFα (10 ng/ml, Thermo Fisher Scientific), doxycycline (1µg/ml, Thermo Fisher Scientific), DSRM-3716 (30 µM, Tocris), IKK-16 (10 µM, Selleckchem), and palbociclib (3 µM, Selleckchem).

#### DNA plasmids

The genome-wide Gattinara sgRNA library (34) was obtained from Addgene (#136986). A custom secondary screening sgRNA library was prepared by selecting protospacer sequences for genes of interest from existing CRISPR KO libraries (see Table S1) (34, 75, 76). Corresponding sgRNA constructs were cloned from an oligonucleotide pool (Twist Bioscience) via PCR amplification and Golden Gate assembly into pRDA_118 (Addgene #133459) digested with Esp3I. After Golden Gate assembly, the plasmid pool was transformed into competent cells (Lucigen Endura electrocompetent *E. coli*) and plated to ensure >50x coverage of sgRNA elements. The cloned sgRNA library was extracted via Plasmid Maxi kit (Qiagen).

Individual sgRNAs targeting genes of interest (see Table S6) were cloned by ligating annealed oligonucleotides into pMCB320 (Addgene #89359) digested with BstXI and Bpu110I (Thermo Fisher). Ligated products were transformed into chemically competent DH5α cells. Lentiviral plasmids for expression of sgRNA-resistant 2xMyc-HRV3C-UFM1 (wildtype and R81C) and 2xMyc-HRV3C-DET1 (wildtype and R26W) were cloned by Gibson assembly of synthetic DNA encoding the corresponding ORF (Twist Biosciences) in place of GFP-Rab34 into pCW-Pgk-GFP-Rab34_hPgk-NeoR plasmid (77). A plasmid for expression of sgRNA-resistant TADA1 was cloned by Gibson assembly of synthetic TADA1-HA-dTAG DNA (Twist Biosciences) in place of Rab34 into pCW-Pgk-Rab34_hPgk-miRFP670-Centrin2 plasmid (78). An inducible HEF1 PiggyBac plasmid was cloned by Gibson assembly of synthetic Flag-HEF1 DNA (Twist Biosciences) in place of SARM1 into PB-Tet-SARM1_EF1a-TetON-T2A-NeoR plasmid (18).

#### Lentivirus production

Lentiviral particles were produced by co-transfection of HEK-293T cells with a lentiviral vector and packaging plasmids (pCMV-VSVG and pCMV-ΔR-8.91 for all constructs except for sgRNAs in pMCB320, for which pCMV-VSVG, pRSV-Rev, and pMDLg/RRE were used). After transfection with polyethyleneimine (linear, MW ∼25,000, Polysciences), virus-containing supernatant was collected, and filtered through a 0.45 µm polyethersulfone filter. For sgRNA constructs, lentiviral supernatants were not concentrated; for other constructs, viral supernatants were concentrated ∼4-fold with Lenti-X Concentrator (Clontech). To assess multiplicity of infection when transducing sgRNA libraries, cells were transduced with a dilution series of lentivirus-containing media. Transduced cells were subsequently passaged in duplicate, with one control replicate and one replicate containing 8 µg/ml puromycin to select for transduced cells. After 120 h, cell viability was measured by CellTiter-Blue (Promega) and quantified using a fluorescence plate reader (Molecular Devices SpectraMax iD3). Comparison of viability between puromycin-selected and unselected replicates provided an estimate of transduction efficiency and multiplicity of infection.

#### Generation of cell lines

Stable cell lines were generated by lentiviral transduction followed by antibiotic selection or FACS sorting to isolate transduced cells. RPE1 cells used for microscopy screening were described previously (33) and were generated by sequential transduction with pCW-Pgk-Cas9-BFP, pCW-Crys-HTR6-3x-mNeonGreen_hPgk-PA-mCherry, pCW-hPgk-miRFP670-Centrin2, and pEF1a-PA-mCherry.

To generate CRISPR mutant cell lines for genes of interest, Cas9-expressing RPE1 cells were transduced with sgRNAs cloned in pMCB320, followed by selection with puromycin to isolate pools of transduced cells (see Table S6). For detailed analysis of *TADA1*, *DET1*, and *UFM1*, clonal KO cell lines were isolated by FACS. Transgene-expressing cell lines were generated by lentiviral transduction, followed by FACS sorting based on co-expressed miRFP670-Centrin or by G418 antibiotic selection (see Table S6). A cell line with inducible HEF1/NEDD9 was generated by transfection of PiggyBac vector along with PiggyBac transposase (kindly provided by N. Dimitrova) and Fugene 6 (Promega), followed by G418 selection. Efficient CRISPR mutagenesis was confirmed for all genes by amplification of the target locus, Sanger sequencing, and deconvolution of sequencing results (see Table S6 for cell line summary) (79).

#### Microscopy-based CRISPR screening

For imaging-based screens, an RPE1 cell line expressing Cas9-BFP, PA-mCherry, HTR6-3XmNeonGreen, and miRFP670-Centrin was transduced with an sgRNA library at low multiplicity of infection (∼0.3). Following puromycin selection for transduced cells, cells were allowed to recover for 5-7 days. Microscopy-based screening was then conducted as described (33). Specifically, cells were seeded in a glass-bottom 6-well plate (CellVis #P06-1.5H-N). After 24 h growth, cells were serum starved for 48 h to induce ciliogenesis. Disassembly was then stimulated by addition of: 10% FBS for 30 h, 15 µM LPA for 30 h, or 10 U/ml thrombin for 24 h. Because 10% FBS led to high autofluorescence, FBS-treated cells were switched to 1% FBS immediately prior to and during imaging (this FBS concentration retained low ciliation while mitigating autofluorescence). Cells were imaged on a widefield epifluorescence microscope (Nikon Ti2-E) equipped with a temperature and CO_2_ control system (Oko labs). The microscope was further equipped with 2 filter turrets in a ‘stage-up’ configuration. Epifluorescent illumination from a Lumencor Spectra III LED light source was provided to one filter turret, and photoactivation illumination from a digital micromirror device (DMD; Mightex Polygon 1000 with large-format illumination front tube assembly) was provided to the second filter turret. High-power 405 nm light from a Sutter LED light source (HPX-L5) was coupled to the DMD via liquid light guide. Images at 20X magnification (Nikon CFI60 Plan-Apo lambda D 20X) were captured on a Hamamatsu Orca Fusion sCMOS camera. For rapid imaging, hardware triggering via a NIDAQ PCIe card was used in conjunction with a piezo-controlled z-stage (Mad City Labs), a multi-band dichroic filter (Semrock #FF409/493/573/652/759-Di01-25×36), and a multi-band clean-up filter (Semrock #FF01-432/515/595/681/809-25).

For each imaging session, one well of a 6-well plate was imaged and photoactivated. Fully automated navigation across the plate, acquisition of images, image analysis, and photoactivation was achieved using the JOBS module of Nikon Elements software (v5.3). Specifically, for each field of view, the Perfect Focus System (Nikon Instruments) was used to define the imaging focal plane. A multi-channel z-stack image spanning 9 µm axially was then acquired via triggered acquisition. Cilia and centrioles were each identified from maximum intensity z-projections using the nis.AI software module (Nikon) for AI-based object identification (see below for details on training). Using the Nikon Elements General Analysis 3 (GA3) module, centriole objects were dilated to facilitate merging of proximal/paired centriole puncta into single objects and then classified as ciliated if overlapping with a ciliary object or non-ciliated if not overlapping with a ciliary object. Regions of interest (ROIs) for photoactivation were then set as circular objects of radius 5.85 µm/ 18 pixels via dilation from the centers of centriole objects.

Photoactivation of each field of view was carried out via a DMD device, using a binary mask for illumination corresponding to the combined ROIs defined above. Specifically, simultaneous illumination by the DMD of all ROIs of a given phenotypic class was achieved using the Stimulation module within Nikon elements, with the ROI mask from above used as the “ROI Definition” parameter. For High/Low photoactivation, cilia-positive ROIs were photoactivated for 6-8 s and cilia-negative ROIs were photoactivated for 0.8-1.3 s. Following photoactivation, an image of the mCherry channel was acquired to verify photoactivation before proceeding to the next field of view. Typically, an entire well (∼500,000 cells) could be imaged, analyzed, and photoactivated in ∼9 h, with two screening sessions per day (see Table S1 for summary parameters for each screen). After each imaging session, photoactivated cells were collected for FACS by trypsinization and sorted on a FACSAria III cell sorter (Becton Dickinson) equipped with a 561 nm laser for excitation of PA-mCherry. Sorted cell populations were frozen and then combined for all wells analyzed for a given screen (yielding ∼300-600-fold coverage of the library sgRNAs).

#### CRISPR screen sgRNA sequencing and data analysis

Genomic DNA was extracted from sorted cell populations using the Blood & Cell Culture DNA Maxi Kit (Qiagen) or PicoPure DNA Extraction Kit (Thermo Scientific). Genomic DNA was then amplified with NEBNext High-Fidelity 2X PCR Master Mix (New England Biolabs), as previously described (18, 80). PCR primers also introduced sample-specific barcodes, adapters for Illumina sequencing, and spacer nucleotides upstream of the protospacer to avoid synchronous readout of sgRNA amplicon constant regions. PCR products were gel-purified, quantified on a Qubit 4 Fluorometer (Invitrogen) with the dsDNA HS Assay Kit (Thermo Scientific), and pooled for sequencing on a NovaSeq X Plus instrument (Illumina) at an average read depth of ∼500 reads per sgRNA. Sequencing data were analyzed as previously described (35). Briefly, trimmed protospacer sequences were extracted from raw sequencing reads using BBduk software (Joint Genome Institute) and aligned to sgRNA library reference sequences via the makeCounts.py script in the casTLE software package, which uses Bowtie to perform alignment with zero mismatches tolerated. The analyzeCounts.py script (v1.0) of casTLE was then used to calculate enrichment/depletion likelihood scores for each gene from the aggregate effects of all associated sgRNAs, as well as to estimate the phenotypic effect size (magnitude of enrichment/depletion). casTLE effect and signed casTLE score are positive when knockout leads to more cilia remaining than in cells with non-targeting control sgRNAs (i.e. a disassembly-defective phenotype) and negative when the knockout gives fewer cilia. Signed casTLE score is the casTLE score carrying the sign of the casTLE effect. To assess fitness phenotypes, sgRNA abundances were compared between the sgRNA plasmid library and sgRNAs amplified from an unsorted cell pool harvested at the time of microscopy-based screening (negative casTLE effect indicates reduced fitness).

Genes for which insufficient sgRNA reads were obtained in microscopy-based screens were masked (blanked in tables; not plotted in figures) on a per screen basis when the gene’s sgRNA coverage or its number of informative sgRNAs fell below thresholds set for that sgRNA library (detailed definitions below). Informative sgRNAs are defined as those with >0 sgRNA counts in either the PA-High or PA-low sample from a given screen. Masking was applied independently per screen, so the number of genes retained differs between screens; fitness-based analyses were exempt from masking. Additionally, masking thresholds differed between the two libraries: for the 2-sgRNA genome-wide library, genes were masked if coverage a gene’s sgRNA coverage was less than 0.075 or if the number of informative sgRNAs was fewer than min(n sgRNA, 2); for the 4-sgRNA validation library, genes were masked if coverage < 0.03 or if the number of informative sgRNAs was fewer than min(n sgRNA, 3). Pairwise comparisons across screens were limited to genes that were not masked in either screen being analyzed.

Coverage measures how well a gene is represented in a given screen’s sorted samples, relative to the non-targeting control sgRNAs of that screen, using raw read counts for gene-targeting and non-targeting control sgRNAs. For screen *s*, *M*_hi_ and *M*_lo_ are defined as the median raw counts of the non-targeting control sgRNAs in the PA-high and PA-low samples of that screen, and *c*_hi,i_ and *c*_lo,i_ represent the raw counts of sgRNA *i* in those two samples. The combined normalized abundance of sgRNA *i* is:

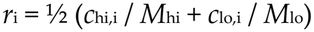

and for a gene *g*, the coverage in that screen is the median of *r*_i_ over the gene’s sgRNAs, further divided by an anchor *A*_s_ equal to the median of *r*_i_ over the non-targeting control sgRNAs themselves:

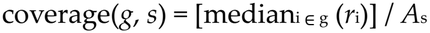

Coverage is therefore expressed in units of the non-targeting control level: 1.0 means the gene’s sgRNAs are as abundant as a typical non-targeting control sgRNA in that screen’s sorted samples. Only the two photoactivation-sorted samples of the screen in question were used to calculate coverage, and coverage in each screen is calculated independently (thus, a gene may be adequately covered under one stimulus and not another). After application of masking based on coverage and the number of informative sgRNAs, the fractions of genes removed were 5.1%, 2.7%, 6.4%, and 11.5% for the genome-wide FBS screen and the validations screens with FBS, LPA, and thrombin, respectively. Masked genes are denoted in Table S1.

#### Training for AI-based image analysis

To enable automated identification of cilia and centrioles, we used the nis.AI module of Nikon Elements software. For training, we manually annotated cilia and centrioles in images of serum-starved wildtype cells acquired under identical imaging conditions to those used for screening. We then used these labeled images for training in nis.AI. Training was conducted separately for the HTR6-NG and miRFP670-Centrin2 markers with 3000-5000 iterations and/or until the training loss curve reached less than 0.01.

#### Immunofluorescence microscopy

Cells grown on coverslips were fixed in 4% paraformaldehyde, ice-cold methanol, or both in succession. For EdU labeling, cells were incubated for 1.5 h with EdU before fixation and analyzed via the Click-iT EdU cell proliferation kit (Thermo Fisher), per manufacturer’s instructions. Fixed coverslips were blocked with PBS + 3% BSA + 5% normal donkey serum, permeabilized with PBS + 0.1% Triton X-100, and incubated with primary antibodies diluted in PBS + 3% BSA (see Table S6). After 5 washes, coverslips were incubated with fluorophore-conjugated secondary antibodies and stained with Hoechst DNA dye. Coverslips were then mounted in Fluoromount-G mounting medium (Electron Microscopy Sciences) and imaged using a Nikon Eclipse Ti-2 widefield microscope equipped with a sCMOS camera (Photometrics Prime BSI), a 60X PlanApo oil objective (NA 1.40; Nikon Instruments), and an LED light source (Lumencor SOLA-V-NIR). Images were acquired using Nikon Elements software.

Widefield fluorescent microscopy images were analyzed using Fiji/ImageJ or Nikon Elements. Unless otherwise noted, quantification of ciliation was determined by manual counting of cilia using centrosomal markers as a reference. All images shown and used for quantification are maximum intensity z-projections. To measure cilium length, the Nikon Elements software segment.AI module was first used to identify cilia (following training using manually labeled reference images) and to generate masks for length measurement. The GA3 analysis module was then used to measure length. To measure p65 nuclear intensity, segment.AI was used to identify nuclei from Hoechst staining (training for nucleus recognition was conducted as described above), and the Nikon GA3 CircleAndRing, GrowObjects, CircularErode, and CircularDilate tools were used to define nuclear versus cytoplasmic regions for each cell (cytoplasmic regions were defined from donut-like regions dilated from the nuclear mask), from which the median intensity was determined. After subtraction of background signal from acellular regions, nuclear-to-cytoplasmic intensity ratios for each cell were determined and plotted in Python (v3.13) using matplotlib (v3.11.2). The same GA3 approach was used for quantification of phospho-S6 cytoplasmic staining, with the median intensity of each replicate was taken as the unit of analysis. Because overall pS6 staining intensity varied between replicates, each replicate was scaled by a multiplicative factor equalizing that replicate’s geometric mean across all twelve cell line × condition groups (factors 0.71, 1.11, 1.12 and 1.13; note: this correction changes the plotted distributions but not the statistics, further described below). Phospho-S6 intensities are plotted on a logarithmic scale because the between-replicate standard deviation scaled with the group mean on a linear scale (r = +0.77, p = 0.004) but not after log transformation (r = +0.17, p = 0.59).

#### Immunoblotting

For immunoblot-based analysis of protein levels in whole cell lysate, cells were plated in 6-well plates, cultured as indicated, and then lysed by scraping on ice in RIPA buffer (50 mM Tris pH 7.4, 150 mM NaCl, 2% Igepal CA-630, 0.25% sodium deoxycholate, 0.5 mM DTT, protease inhibitors). After incubation on ice for 10 min, lysates were centrifuged at 20,000 x *g* for 10 min at 4°C and supernatants collected. Protein concentrations were determined using Bio-Rad Protein Assay reagent, and lysates diluted as needed to normalize protein concentrations.

For SDS-PAGE and immunoblotting, lysates were separated on NuPAGE 4-12% Bis-Tris protein gels (Invitrogen) in MOPS buffer and then transferred to PVDF membrane (Millipore Sigma). Membranes were blocked with 3%(w/v) non-fat dry milk in PBST for 1 h at room temperature. Blocked membranes were washed with PBST for 5 min and incubated with primary antibodies in PBST for 16 h at 4°C (note: TBST was used in place of PBST for phospho-Aurora-A immunoblotting; see Table S6 for antibodies). Membranes were then washed with PBST three times, incubated with Protein A-HRP or anti-mouse-HRP for 1 h at room temperature, washed again three times in PBST, and developed using Clarity Western ECL Substrate (Bio-Rad). Membranes were imaged on a ChemiDoc Touch imager (Bio-Rad) according to manufacturer’s instructions.

#### RNA-Seq analysis

RPE1 wildtype and *TADA1* knockout cells (polyclonal pool; see Table S6) were serum starved for 48 h and then stimulated with 10% FBS. Cells were collected at 0, 2, 10 and 24 h timepoints after serum addition, with two replicates per genotype and timepoint (16 samples). Total RNA was extracted with the Qiagen RNeasy Mini Kit (#74104), and 500 ng of extracted RNA was used as input for library preparation. First, polyA-containing mRNA was purified using mRNA capture beads prior to fragmentation (Watchmaker mRNA Library Prep Kit). Following first-strand synthesis with random primers, second strand synthesis and A-tailing were done in a combined reaction in which dUTP replaced dTTP, marking the second strand. The A-tailed, double-stranded cDNA was ligated to adapters carrying a complementary 3’ T overhang. During library amplification, only adapter-ligated fragments were enriched, and the uracil-containing second strand was not amplified. As a result, the final library derives only from the first-strand cDNA and preserves transcript strand orientation. Indexed libraries were quantified by RT-PCR using a commercially available kit (KAPA Biosystems), and insert size distribution was determined via LabChip GX or Agilent TapeStation. Samples with a yield of ≥0.5 ng/ul were used for sequencing.

Sample concentrations were normalized to 2.0 nM and loaded onto an Illumina NovaSeq X Plus flow cell at a concentration that yields ∼25 million passing filter clusters per sample. Samples were sequenced using 101-bp paired-end sequencing on an Illumina NovaSeq X Plus. The 10-bp unique dual index was read during additional sequencing reads that automatically follow the completion of read 1. A positive control (prepared bacteriophage Phi X library) provided by Illumina was spiked into every lane at a concentration of 0.3% to monitor sequencing quality in real time. After de-multiplexing, read quality was assessed with FastQC v0.12.1 and summarized with MultiQC v1.33. Adapters and low-quality bases were removed with Trimmomatic v0.40 in paired-end mode (ILLUMINACLIP:TruSeq3-PE.fa:2:30:10 LEADING:3 TRAILING:3 MINLEN:36). Trimmed reads were aligned with HISAT2 v2.2.2 to a GRCh38 index built from the Ensembl release 109 primary assembly (with splice sites and exons from the matching GTF) and sorted with samtools v1.18. Gene-level counts were generated with htseq-count v0.12.4 against the same GTF in reverse-stranded mode (-s reverse, as required for dUTP libraries) with otherwise default parameters.

For assessment of differential gene expression, genes were retained for analysis if they had ≥10 counts in ≥2 samples, giving 15,953 genes. Counts were analyzed in R with DESeq2 (81), which fits a negative-binomial generalized linear model per gene with a genotype × timepoint design, using empirical-Bayes shrinkage of dispersion estimates toward a fitted mean–dispersion trend to stabilize variance estimation at low replication. Genes whose serum response differs between genotypes were identified from a per-timepoint interaction contrast – the KO serum response at that timepoint minus the WT response, tested by Wald statistic. Unless otherwise specified, “interaction” refers to this contrast. At 2 h, 297 genes had a significant interaction (Benjamini-Hochberg [BH]-adjusted *P* < 0.05), of which 248 had a negative interaction coefficient, indicating a reduced serum response in the knockout. In addition, a timepoint-varying genotype effect was tested by likelihood-ratio test (LRT) on a separate fit, comparing a full model with explicit genotype × timepoint interaction terms against a reduced model lacking them (3 degrees of freedom, one interaction term per post-stimulation timepoint). The LRT asks whether any interaction term improves the fit; it returns a single *P* value but no fold-change estimates, whereas the Wald contrast asks whether it differs at one nominated timepoint and provides an effect size. Of the 12,241 genes testable by both fits, 717 were LRT-significant and 296 (of the 297 above) were Wald-significant at 2 h, sharing 277.

Log_2_ fold-changes used for ranking and display were shrunken by adaptive shrinkage (lfcShrink(type = “ashr”)) (82), which moves each estimate toward zero by an amount that increases with its standard error, so that imprecise estimates from low-count genes do not dominate rankings. Because the interaction estimate is a difference of two log_2_ fold-changes, its standard error is larger, and it is shrunken more strongly than main effects. Quoted effect sizes (interaction coefficients and the percentage reductions derived from them) are therefore unshrunken maximum-likelihood estimates. These values equal the difference between the knockout and wildtype log_2_ fold-changes and correspond to fold-change ratios computed from the normalized counts. Both shrunken and unshrunken estimates are given in Table S2. Because DESeq2 applies independent filtering before multiple-testing correction, the set of genes entering the BH-correction is contrast-specific (12,550, 12,241 and 12,860 genes at 2, 10 and 24 h; 12,241 for the likelihood-ratio test).

To assess the prevalence of gene expression changes across the timecourse, the genes testable for the interaction at each timepoint were partitioned by their wildtype response into three mutually exclusive sets: induced more than 2-fold (BH-adjusted P < 0.05 and shrunken wildtype log_2_ fold-change > 1), repressed more than 2-fold (BH-adjusted P < 0.05 and log_2_ fold-change < −1), and a remainder comprising all other genes (those changing less than 2-fold or not significantly changed).

Associations with transcription factors and other gene sets in MSigDB were tested by rank-based enrichment analyses in fgsea, an implementation of gene set enrichment analysis whose permutation algorithm permits accurate multiple-testing correction (83). Genes were ranked by the 2 h interaction Wald statistic, and the full vector of 15,931 genes was used; where multiple Ensembl identifiers mapped to one symbol, the entry with the largest absolute statistic was retained. Sets were tested from two MSigDB C3:TFT collections (MSigDB 2026.1.Hs) (84, 85): GTRD (506 sets, 426 tested), derived from ChIP-seq binding sites in the Gene Transcription Regulation Database (86), and TFT_Legacy (610 sets, 602 tested), based on conserved promoter motifs (52). Specifically, TFT_Legacy sets comprise genes with at least one predicted TRANSFAC (v7.4) motif occurrence within ±2 kb of the transcription start site (52). Gene sets were required to contain at least 15 ranked genes and no more than 50% of the query gene set (7,965 genes; no set exceeded this upper bound). Enrichment used 10,000 permutations under a fixed seed, and P values were BH-adjusted within each collection.

Due to the absence of many transcription factors from the MSigDB C3:TFT:GTRD ChIP-seq collection, we also analyzed the ChEA3 “ReMap ChIP-seq” library (53), which contains per-factor target sets for 297 human factors from ReMap 2018 ChIP-seq peak calls (87). A factor was tested if its own gene was expressed (baseMean ≥ 10) and it bound at least 15 serum-induced genes (227 of 297 factors). Serum-induced genes were defined as those with baseMean > 10 whose mean wildtype and knockout unshrunken 2 h log_2_ fold-change exceeded 1 (562 genes). For each factor, the unshrunken 2 h interaction log_2_ fold-change was regressed, across serum-induced genes, on the wildtype 2 h log_2_ fold-change and an indicator of whether the factor binds the gene. A negative coefficient on the indicator (β, log_2_ units) means the factor’s targets lose more induction in the knockout than other genes with the same wildtype induction. The adjustment is needed because strongly induced genes have more induction to lose, which would otherwise bias targets of strong inducers toward appearing blunted. Factors with β < 0 and BH-adjusted P < 0.05 across the 227 tested were called blunted.

To assess the effects of *TADA1* knockout across target sets of interest, six overlapping sets of serum-induced genes were defined: NF-κB-bound (any of RELA, RELB, NFKB1, NFKB2; n = 124); mitogenic-bound (any of SRF, ELK1, ELK4, EGR1, MYC, E2F1; n = 117); SRF-bound (n = 55); NF-κB-exclusive (NF-κB-bound and not mitogenic-bound; n = 57); mitogenic-exclusive (mitogenic-bound and not NF-κB-bound; n = 50); and a co-occupied set (NF-κB-bound and mitogenic-bound; n = 67).

Over-representation analysis of KEGG pathways used the one-sided Fisher exact test in fora (fgsea package). Of the 372 human pathways (retrieved 2026-08-23), 8 global overview maps were excluded because they aggregate other pathways, and a further 35 were excluded because fewer than 10 of their genes were in the background set, leaving 329 that were tested. The background was the 12,549 unique gene symbols with a testable 2 h interaction (corresponding to 12,550 Ensembl genes). Three query sets were tested: all 297 significant interaction genes, the 248 with reduced induction, and the 49 with increased induction. P values were BH-adjusted across the 329 pathways separately for each query.

### Quantification and statistical analysis

For statistical analysis of CRISPR screens, the maximum-likelihood casTLE method (35) was used, and random permutations of control non-targeting sgRNAs were used to determine statistical significance. To pre-process sgRNA sequencing data, sgRNA reads were trimmed using BBDuk (BBTools 39.01) and aligned with bowtie 1.3. Screen coverage filtering, figures and tables were produced in Python 3.11. Analyses of RNA-Seq data were performed in R 4.5.3 (Bioconductor 3.22) using DESeq2 1.50.2, ashr 2.2-63, fgsea 1.36.2 and msigdbr 26.1.0. Full package and analysis scripts are recorded in the Zenodo deposit (see below). For RNA-Seq analyses, statistical tests analyses were two-sided except the over-representation tests, which are one-sided by design. Multiple testing was controlled by the Benjamini–Hochberg procedure within each family, with the family stated wherever a corrected value is reported. Confidence intervals for regression coefficients are 95% normal-theory intervals. Statistical analyses of ciliation, median cilia length, and median nuclear-to-cytoplasmic ration of p65 intensity were based on t-test (two-sided, unpaired, unequal variance with Welch’s correction). For comparisons of phospho-S6 cytoplasmic intensity, log-transformed replicate medians were analyzed by randomized-block ANOVA with condition and cell line as fixed factors and replicate as a block (a significant replicate effect in the uncorrected data (F(3,33) = 5.04, P = 0.006) motivated the blocked design). Comparisons of wildtype versus each mutant line within a condition were evaluated as planned two-sided contrasts against the pooled error term (33 d.f.; P values not adjusted for multiple comparisons), as was the condition × cell line interaction (F(6,33) = 3.78, P = 0.006). The number of replicate experiments, definitions of center and dispersion, and other statistical test details can be found in the Figure Legends. *P* values were calculated using Graphpad Prism software and Python (v3.13, with numpy 2.5 and scipy 1.18).

## Data and code availability

- Sequencing data from CRISPR screens are deposited in the NCBI Sequence Read Archive under accession number BioProject: PRJNA1537102
- Sequencing data from RNA-Seq experiments are deposited in the NCBI GEO repository under accession number: GSE349216
- Code for the analyses described here is deposited at Zenodo under doi: 10.5281/zenodo.23895711
- Any additional information regarding the data reported in this paper is available from the corresponding author upon request.

