## Supplemental Figures for "Microscopy-based CRISPR screening reveals transcriptional control of cilia disassembly via an NF-κB–STAGA–HEF1 axis"

Correspondence: David Breslow, david.breslow@yale.edu


This PDF includes:

- Figures S1 to S6

Other supporting materials for this manuscript include:

- Table S1. Genome-wide and validation CRISPR screen data
- Table S2. RNA-Seq differential expression analysis master sheet
- Table S3. RNA-Seq time-course partition analysis
- Table S4. RNA-Seq gene set enrichment analyses
- Table S5. RNA-Seq supplementary figure source data
- Table S6. Key resources and cell lines

### Figure S1

**A**

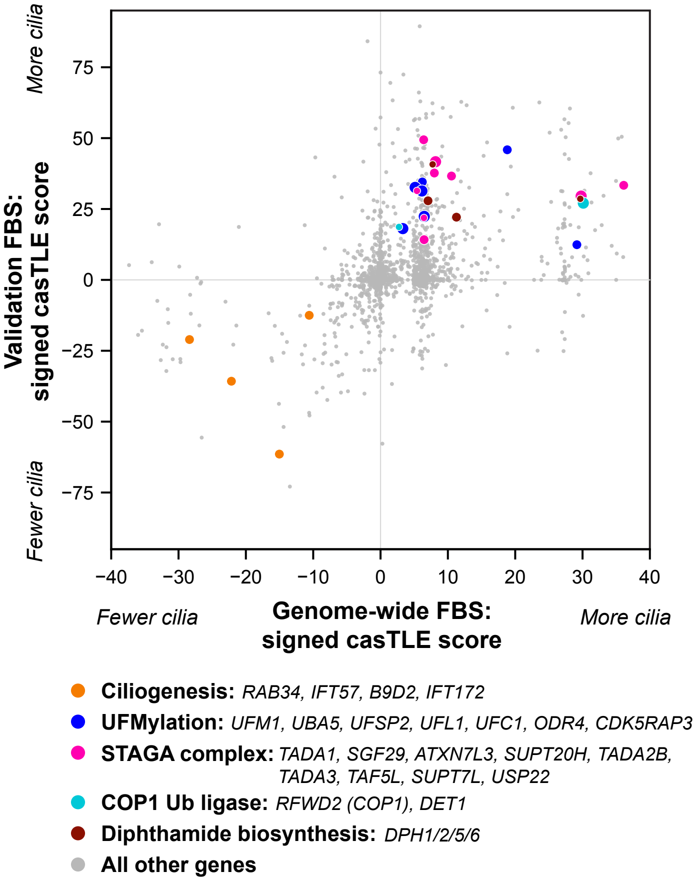


More cilia
Validation FBS: signed casTLE score
Fewer cilia
75
50
25
0
−25
−50
−75
−40
−30
−20
−10
0
10
20
30
40
Fewer cilia
Genome-wide FBS: signed casTLE score
More cilia
Ciliogenesis: RAB34, IFT57, B9D2, IFT172
UFMylation: UFM1, UBA5, UFSP2, UFL1, UFC1, ODR4, CDK5RAP3
STAGA complex: TADA1, SGF29, ATXN7L3, SUPT20H, TADA2B, TADA3, TAF5L, SUPT7L, USP22
COP1 Ub ligase: RFWD2 (COP1), DET1
Diphthamide biosynthesis: DPH1/2/5/6
All other genes


**B**

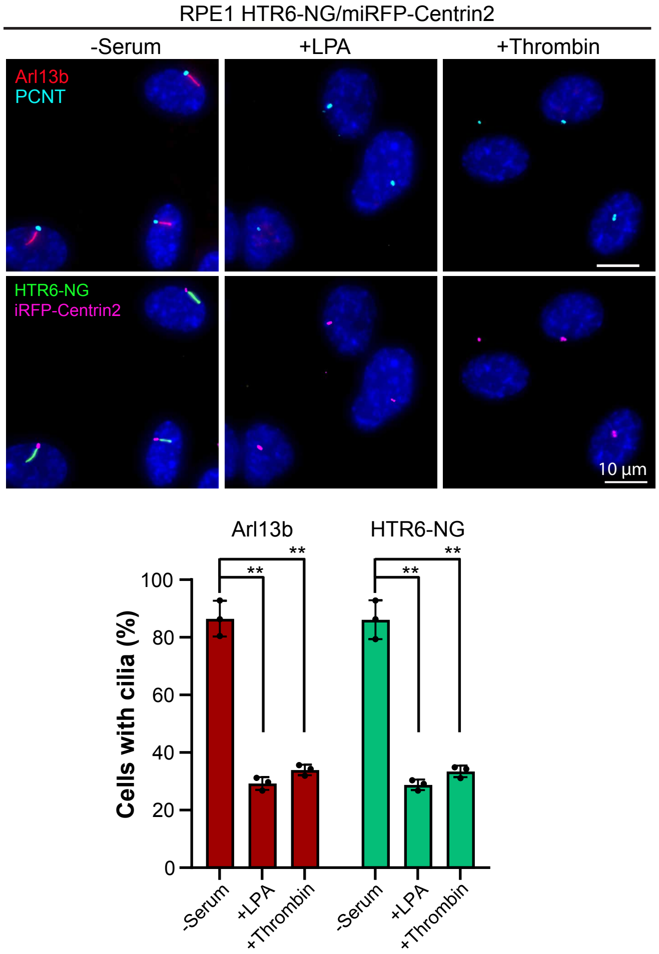


RPE1 HTR6-NG/miRFP-Centrin2
-Serum
+LPA
+Thrombin
Arl13b
PCNT
HTR6-NG
iRFP-Centrin2
10 µm
Arl13b
HTR6-NG
**
**
**
**
Cells with cilia (%)
100
80
60
40
20
0
-Serum
+LPA
+Thrombin
-Serum
+LPA
+Thrombin

**Figure S1**. **Validation of screen results for FBS-induced cilia disassembly.**

**(A)** Signed casTLE scores are compared for the validation versus genome-wide screens for FBS-induced cilia disassembly across the 1623 genes retained by the coverage filter in both screens. Highlighted datapoints indicate genes encoding components of pathways/complexes of interest (as in Fig. 1E); four representative ciliogenesis genes are shown in orange.

**(B)** Top: Immunofluorescence analysis of markers for cilia (Arl13b) and centrioles (Pericentrin; PCNT) in RPE1 cells expressing HTR6-3xmNeonGreen (HTR6-NG) and miRFP670-Centrin2 used for screening. Serum-starved cells were treated for 30 h with 15 μM LPA or 10 U/ml thrombin, as indicated. Bottom: Quantification of ciliation analyzed as above. Bars show means from 3 independent experiments (circles, $N > 85$ cells each). Asterisks denote $P < 0.01$.

### Figure S2

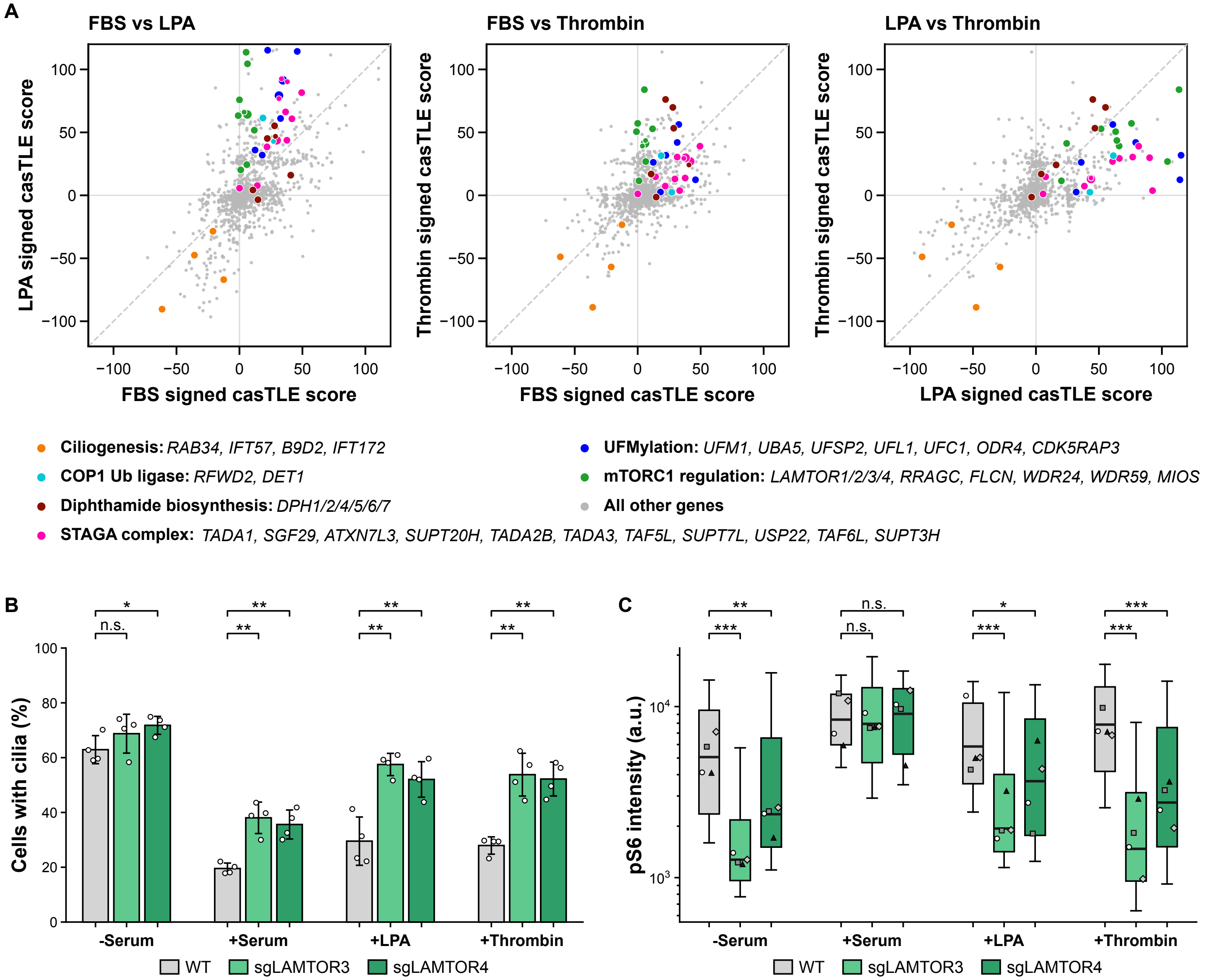


A
FBS vs LPA
LPA signed casTLE score
FBS signed casTLE score
100
50
0
−50
−100
−100
−50
0
50
100
FBS vs Thrombin
Thrombin signed casTLE score
FBS signed casTLE score
100
50
0
−50
−100
−100
−50
0
50
100
LPA vs Thrombin
Thrombin signed casTLE score
LPA signed casTLE score
100
50
0
−50
−100
−100
−50
0
50
100
Ciliogenesis: RAB34, IFT57, B9D2, IFT172
COP1 Ub ligase: RFWD2, DET1
Diphthamide biosynthesis: DPH1/2/4/5/6/7
STAGA complex: TADA1, SGF29, ATXN7L3, SUPT20H, TADA2B, TADA3, TAF5L, SUPT7L, USP22, TAF6L, SUPT3H
UFMylation: UFM1, UBA5, UFSP2, UFL1, UFC1, ODR4, CDK5RAP3
mTORC1 regulation: LAMTOR1/2/3/4, RRAGC, FLCN, WDR24, WDR59, MIOS
All other genes
B
Cells with cilia (%)
100
80
60
40
20
0
* n.s.
** **
** **
** **
-Serum
+Serum
+LPA
+Thrombin
WT
sgLAMTOR3
sgLAMTOR4
C
pS6 intensity (a.u.)
$10^4$
$10^3$
** ***
n.s. n.s.
* ***
*** ***
-Serum
+Serum
+LPA
+Thrombin
WT
sgLAMTOR3
sgLAMTOR4

**Figure S2. Comparison of screen results across different cilia disassembly stimuli.**

**(A)** Signed casTLE scores are compared between pairs of validation screens, for genes retained in both screens of each pair. Left: FBS versus LPA (n=1790 genes); middle: FBS versus thrombin (n=1692 genes); right: LPA versus thrombin (n=1684, genes). Genes of interest are highlighted as in Fig. 2.

**(B)** Quantification of ciliation in wildtype RPE1 cells and the indicated *LAMTOR3* and *LAMTOR4* knockout cells, assessed using Arl13b and PCNT as ciliary and centriolar markers, respectively. Cells were serum-starved or stimulated with serum, 15 µM LPA or 10 U/ml thrombin for 24 h. Bars show means from 4 independent experiments (circles, $N > 85$ cells each). Asterisks denote significant differences in mean between wildtype and each mutant line within each condition (*, $P < 0.05$; **, $P < 0.01$; ***, $P < 0.001$; n.s., not significant).

**(C)** Quantification of cytoplasmic phospho-S6 (pS6) intensities from the same cells and conditions as in (B). Boxes show the median and interquartile range of the pooled single-cell distribution ($N > 400$); whiskers denote the 10th and 90th percentiles; symbols show the median of each of four independent replicates. Intensities are scaled per replicate and plotted on a log scale (see Methods). Asterisks denote significant differences between wildtype and each mutant line within a condition as in (B), using randomized-block ANOVA with replicate as a block.

### Figure S3

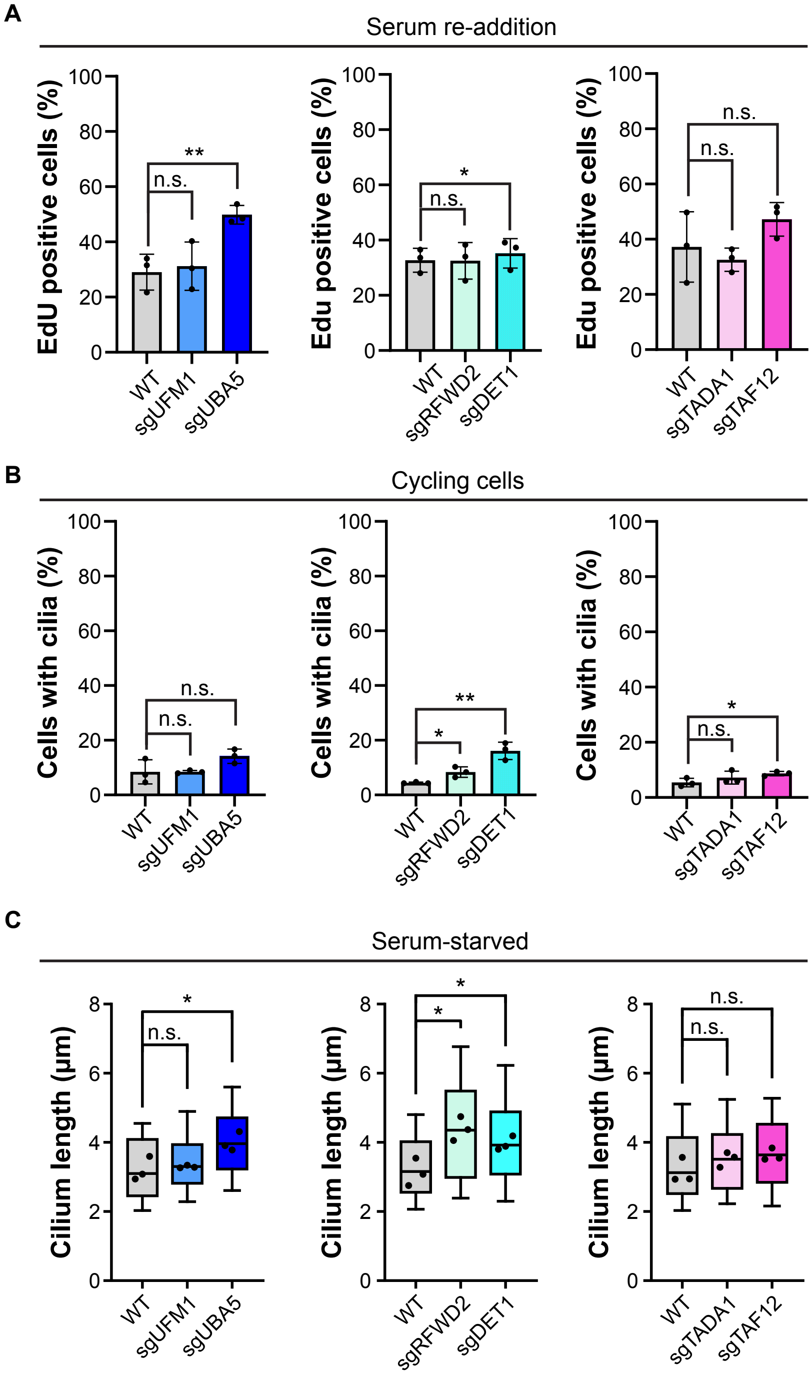

A
Serum re-addition
EdU positive cells (%)
0 20 40 60 80 100
n.s.
**
WT
sgUFM1
sgUBA5
Edu positive cells (%)
0 20 40 60 80 100
n.s.
*
WT
sgRFWD2
sgDET1
Edu positive cells (%)
0 20 40 60 80 100
n.s.
n.s.
WT
sgTADA1
sgTAF12
B
Cycling cells
Cells with cilia (%)
0 20 40 60 80 100
n.s.
n.s.
WT
sgUFM1
sgUBA5
Cells with cilia (%)
0 20 40 60 80 100
*
**
WT
sgRFWD2
sgDET1
Cells with cilia (%)
0 20 40 60 80 100
n.s.
*
WT
sgTADA1
sgTAF12
C
Serum-starved
Cilium length (µm)
0 2 4 6 8
n.s.
*
WT
sgUFM1
sgUBA5
Cilium length (µm)
0 2 4 6 8
*
*
WT
sgRFWD2
sgDET1
Cilium length (µm)
0 2 4 6 8
n.s.
n.s.
WT
sgTADA1
sgTAF12

**Figure S3**. **Characterization of roles for UFMylation, COP1 ubiquitin ligase, and STAGA complex in cilia disassembly.**

**(A)** Quantification of EdU labeling 24 h after serum re-addition to serum-starved wildtype RPE1 cells and the indicated CRISPR knockout cells. Bars show means from 3 independent experiments (circles, $N > 75$ cells each). Asterisks denote significance as in (A).

**(B)** Quantification of ciliation in cycling wildtype RPE1 cells and the indicated CRISPR knockout cells, assessed using Arl13b and PCNT as ciliary and centriolar markers, respectively. Bars show means from 3 independent experiments (circles, $N > 95$ cells each). Asterisks denote significance (*, $P < 0.05$; **, $P < 0.01$; n.s., not significant).

**(C)** Quantification of cilium length in RPE1 wildtype (WT) cells and the indicated CRISPR knockout cells. Circles show median length from 3 replicate experiments; Box and whisker plots show distribution of cilia length across all cilia analyzed ($N > 125$) with median, interquartile range, and $10^{th}/90^{th}$ percentiles indicated. Asterisks denote significance (*, $P < 0.05$; n.s., not significant).

### Figure S4

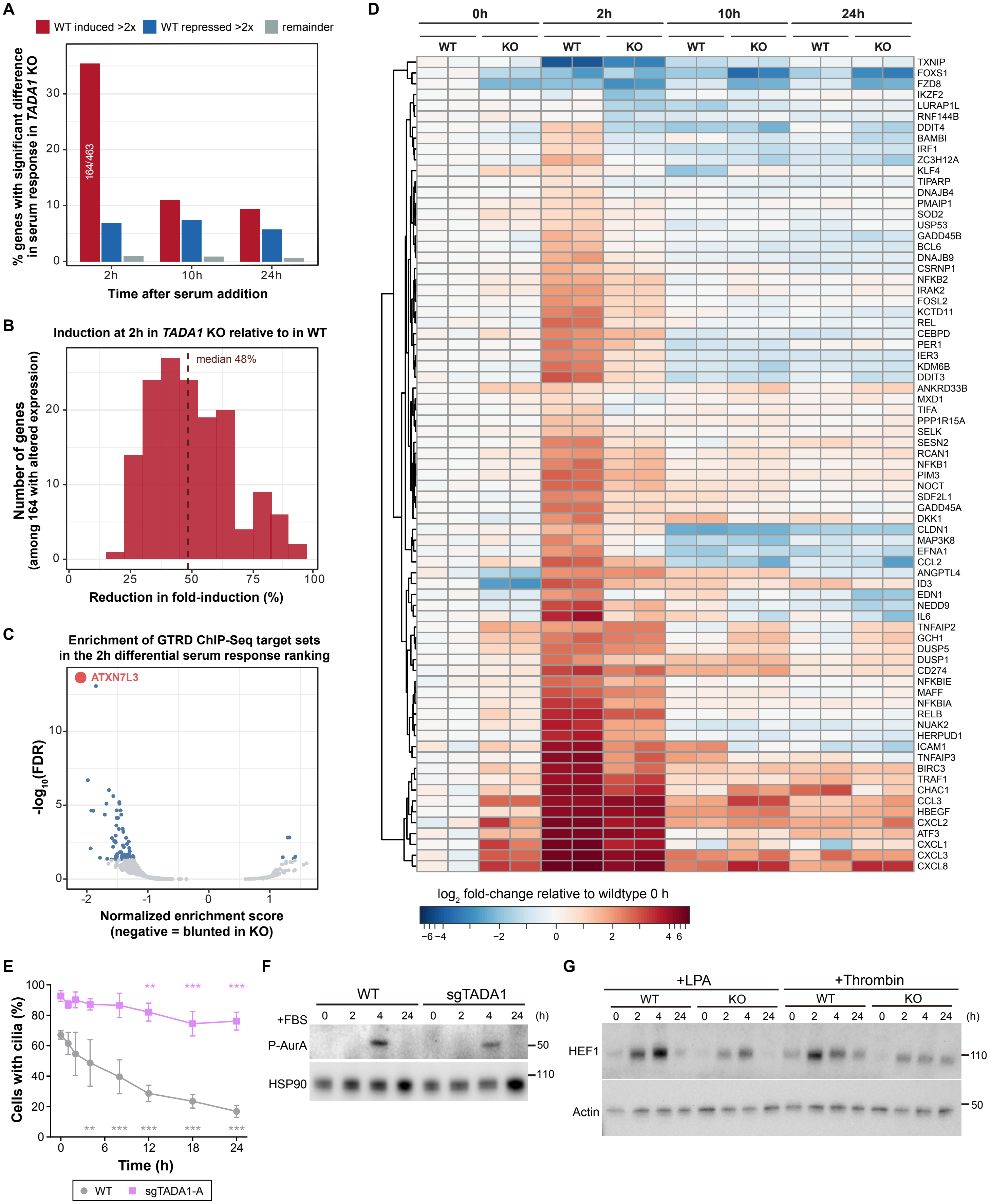


A
WT induced >2x
WT repressed >2x
remainder
% genes with significant difference in serum response in *TADA1* KO
0
10
20
30
164/463
2h
10h
24h
Time after serum addition
B
Induction at 2h in *TADA1* KO relative to in WT
median 48%
Number of genes
(among 164 with altered expression)
0
10
20
0
25
50
75
100
Reduction in fold-induction (%)
C
Enrichment of GTRD ChIP-Seq target sets in the 2h differential serum response ranking
ATXN7L3
$-\log_{10}$(FDR)
0
5
10
-2
-1
0
1
Normalized enrichment score
(negative = blunted in KO)
D
0h
2h
10h
24h
WT
KO
WT
KO
WT
KO
WT
KO
TXNIP
FOXS1
FZD8
IKZF2
LURAP1L
RNF144B
DDIT4
BAMBI
IRF1
ZC3H12A
KLF4
TIPARP
DNAJB4
PMAIP1
SOD2
USP53
GADD45B
BCL6
DNAJB9
CSRNP1
NFKB2
IRAK2
FOSL2
KCTD11
REL
CEBPD
PER1
IER3
KDM6B
DDIT3
ANKRD33B
MXD1
TIFA
PPP1R15A
SELK
SESN2
RCAN1
NFKB1
PIM3
NOCT
SDF2L1
GADD45A
DKK1
CLDN1
MAP3K8
EFNA1
CCL2
ANGPTL4
ID3
EDN1
NEDD9
IL6
TNFAIP2
GCH1
DUSP5
DUSP1
CD274
NFKBIE
MAFF
NFKBIA
RELB
NUAK2
HERPUD1
ICAM1
TNFAIP3
BIRC3
TRAF1
CHAC1
CCL3
HBEGF
CXCL2
ATF3
CXCL1
CXCL3
CXCL8
$\log_2$ fold-change relative to wildtype 0 h
−6
−4
−2
0
2
4
6
E
Cells with cilia (%)
0
20
40
60
80
100
** *** ***
** *** *** *** ***
0
6
12
18
24
Time (h)
WT
sgTADA1-A
F
WT
sgTADA1
+FBS
0 2 4 24 0 2 4 24 (h)
P-AurA
50
HSP90
110
G
+LPA
+Thrombin
WT
KO
WT
KO
0 2 4 24 0 2 4 24 0 2 4 24 0 2 4 24 (h)
HEF1
110
Actin
50

**Figure S4. TADA1-mediated gene expression promotes cilia disassembly.**

**(A)** Percentage of genes with a significant genotype × timepoint interaction (BH-adjusted $P < 0.05$) is shown for each wildtype response class at each timepoint. Classes are defined separately at each timepoint from the wildtype response: induced > 2-fold or repressed > 2-fold (BH-adjusted $P < 0.05$ and $|\log_2$ fold-change$| > 1$), and a remainder comprising all other genes. Within a timepoint the classes are mutually exclusive and together include all genes testable for the interaction. Numbers on the highlighted 2 h induced bar are significant/tested genes. Full statistics are in Table S3.

**(B)** Reduction in fold-induction is shown for the 152 of 164 genes induced > 2-fold in wildtype cells at 2 h (as in A) with a significant interaction whose induction was reduced in *TADA1* KO cells (the remaining 12 showed increased induction). The plotted reduction equals 100 × (1 − 2^b), where b is the unshrunken 2 h interaction $\log_2$ fold-change (see Methods). Dashed line, median.

**(C)** Gene set enrichment analysis (fgsea) of MSigDB C3 TFT:GTRD transcription factor target sets. All 15,931 expressed genes (one per gene symbol, no significance cutoff) were ranked by the DESeq2 Wald statistic for the 2 h interaction; sets with at least 15 genes in this list were tested (426 of 506). Each point is one set, plotted by normalized enrichment score (NES; enrichment score scaled to random sets of the same size, so that sets of different sizes are comparable) against $-\log_{10}$(FDR). Negative NES indicates a reduced serum response in *TADA1* KO cells. Gray, not significant; blue, FDR < 0.05; red, ATXN7L3 target genes, the top-ranked set by both NES and FDR.

**(D)** Gene expression heatmap from Fig. 4A at full size, with the same genes, values, clustering, and color scale, with each gene labeled.

**(E)** Quantification of ciliation (assessed by Arl13b and FOP staining) in wildtype and *TADA1* KO RPE1 cells following addition of serum to serum-starved cells. Bars show means from 4 independent experiments (N > cells each); error bars show standard deviations. Asterisks denote timepoints with significant difference in mean relative to serum-starved cells (**, $P < 0.01$; ***, $P < 0.001$; ****, $P < 0.0001$).

**(F)** Immunoblot analysis of phospho-Aurora A (P-AurA) and HSP90 in serum-starved RPE1 cells (wildtype or sgTADA1-A) following serum stimulation for the indicated times. One of three representative experiments.

**(G)** Immunoblot analysis of HEF1/NEDD9 and actin in serum-starved RPE1 WT and *TADA1* KO-A cells following stimulation with 15 µM LPA or 10 U/ml thrombin for the indicated durations. One of three representative experiments.

### Figure S5

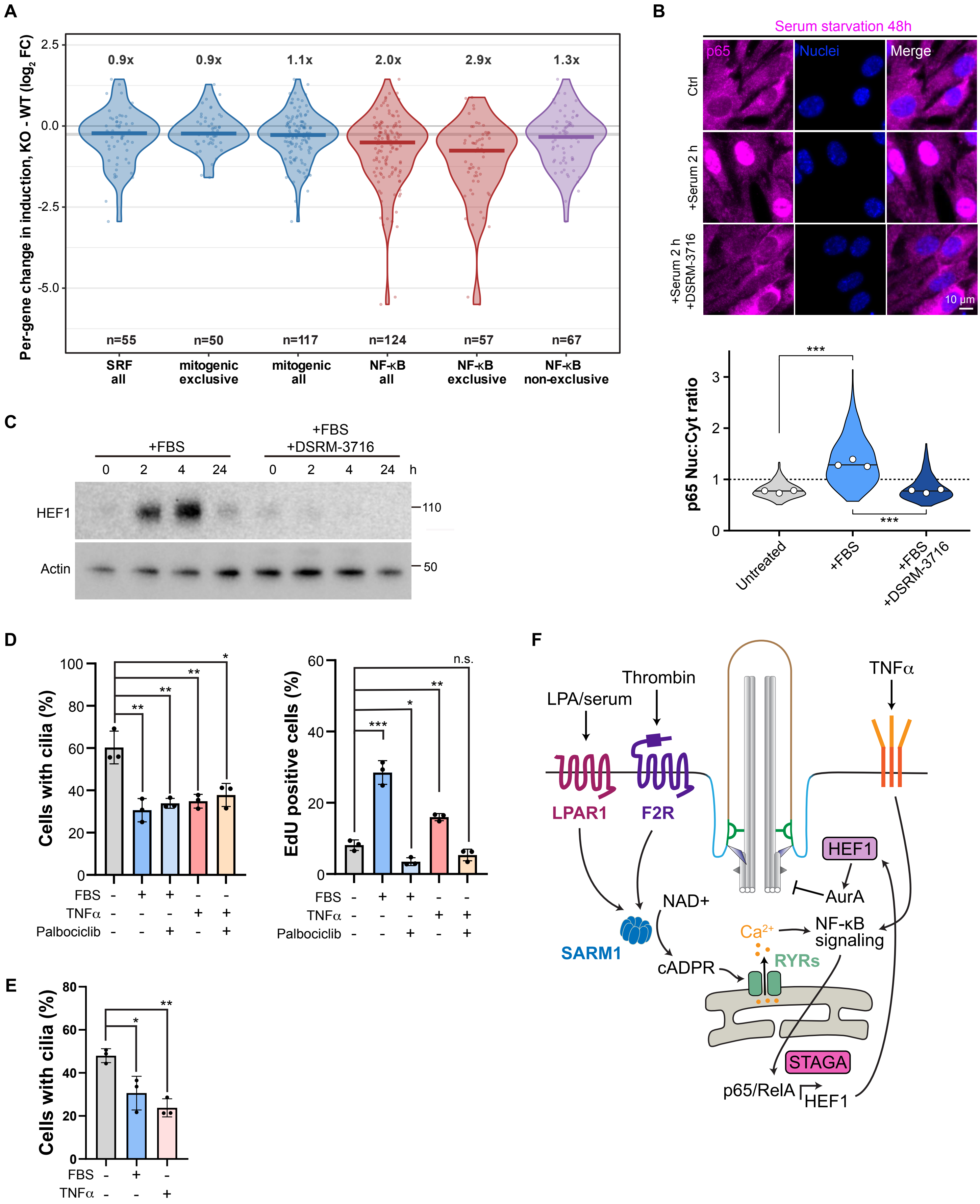


A
Per-gene change in induction, KO - WT ($log_2$ FC)
2.5
0.0
-2.5
-5.0
0.9x
0.9x
1.1x
2.0x
2.9x
1.3x
n=55
n=50
n=117
n=124
n=57
n=67
SRF all
mitogenic exclusive
mitogenic all
NF-κB all
NF-κB exclusive
NF-κB non-exclusive
B
Serum starvation 48h
p65
Nuclei
Merge
Ctrl
+Serum 2 h
+Serum 2 h +DSRM-3716
10 µm
p65 Nuc:Cyt ratio
3
2
1
0
***
***
Untreated
+FBS
+FBS +DSRM-3716
C
+FBS
+FBS +DSRM-3716
0 2 4 24 0 2 4 24 h
HEF1
110
Actin
50
D
Cells with cilia (%)
100
80
60
40
20
0
**
**
**
*
FBS - + + - -
TNFα - - - + +
Palbociclib - - + - +
EdU positive cells (%)
60
40
20
0
***
*
**
n.s.
FBS - + + - -
TNFα - - - + +
Palbociclib - - + - +
E
Cells with cilia (%)
80
60
40
20
0
*
**
FBS - + -
TNFα - - +
F
LPA/serum
Thrombin
TNFα
LPAR1
F2R
HEF1
AurA
NAD+
SARM1
cADPR
$Ca^{2+}$
RYRs
NF-κB signaling
STAGA
p65/RelA
HEF1

**Figure S5. NF-κB-mediated gene expression promotes cilium disassembly.**

**(A)** Change in 2 h serum induction between genotypes (knockout minus wildtype unshrunken $\log_2$ fold-change) for serum-induced genes, grouped by ChIP-seq occupancy in the ChEA3 ReMap library. Mitogenic factors: SRF, ELK1, ELK4, EGR1, MYC and E2F1; NF-κB factors: RELA, RELB, NFKB1 and NFKB2. Groups: SRF targets (n = 55), mitogenic-exclusive (n = 50), all mitogenic (n = 117), all NF-κB (n = 124), NF-κB-exclusive (n = 57) and NF-κB non-exclusive (n = 67). Note: the groups overlap by design: SRF targets are a subset of all mitogenic targets; the 67 NF-κB non-exclusive genes are bound by both factor classes and are included in both "all" groups; the "exclusive" groups are bound by only one class. Blue, mitogenic; red, NF-κB; purple, bound by both. Points are individual genes, violins show their distribution, and bars mark group medians. The grey band marks the shift across all 562 serum-induced genes (median knockout minus median wildtype $\log_2$ fold-change, −0.26); values above each violin give the group median as a multiple of this shift (both on the $\log_2$ scale).

**(B)** Top: Immunofluorescent staining of p65/RelA in serum-starved wildtype RPE1 cells after treatment with 10% FBS, 15 μM LPA, or 10 U/ml thrombin (2 h for FBS and LPA; 1 h for thrombin). Where indicated cells were treated with 30 μM DSRM-3716 (SARM1 inhibitor) for 1h prior to and during stimulation. Scale bar: 10 μm. Bottom: Quantification of nuclear (Nuc) to cytoplasmic (Cyt) intensity ratio of p65. Circles show median ratios from 3 independent experiments; violins show distribution of nuclear-to-cytoplasmic ratio across all cells analyzed (n > 320), with line indicating median. Asterisks denote significant differences in median ratio ***, $P < 0.001$).

**(C)** Immunoblot analysis of HEF1/NEDD9 and actin in serum-starved wildtype RPE1 cells following serum stimulation for the indicated times in the presence or absence of 30 μM DSRM-3716. One of three representative experiments.

**(D)** Quantification of ciliation (left: assessed by Arl13b and PCNT staining) and of EdU labeling (right) in wildtype RPE1 cells that were serum-starved and then treated for 14 h with 10% FBS or 10 ng/ml TNFα in the presence or absence of 3 μM palbociclib (CDK4/6 inhibitor), as indicated. Bars show means from 3 independent experiments (circles, N > 95 cells each). Asterisks denote significance (*, $P < 0.05$; **, $P < 0.01$; ***, $P < 0.001$; n.s., not significant).

**(E)** Quantification of ciliation (assessed by Arl13b and PCNT staining) in NIH-3T3 cells that were serum-starved and then treated for 24 h with 10% FBS or 10 ng/ml TNFα, as indicated. Bars show means from 3 independent experiments (circles, N > 75 cells each). Asterisks denote significance as in D.

**(F)** Overview of cilia disassembly pathways in which GPCRs F2R and LPAR1 stimulate SARM1-mediated calcium signaling, which in turn promotes NF-κB pathway activation and STAGAdependent gene expression. A key target gene is HEF1/NEDD9, an activator of Aurora A-mediated cilia disassembly. TNFα can also induce cilia disassembly via stimulation of NF-κB signaling.

### Figure S6

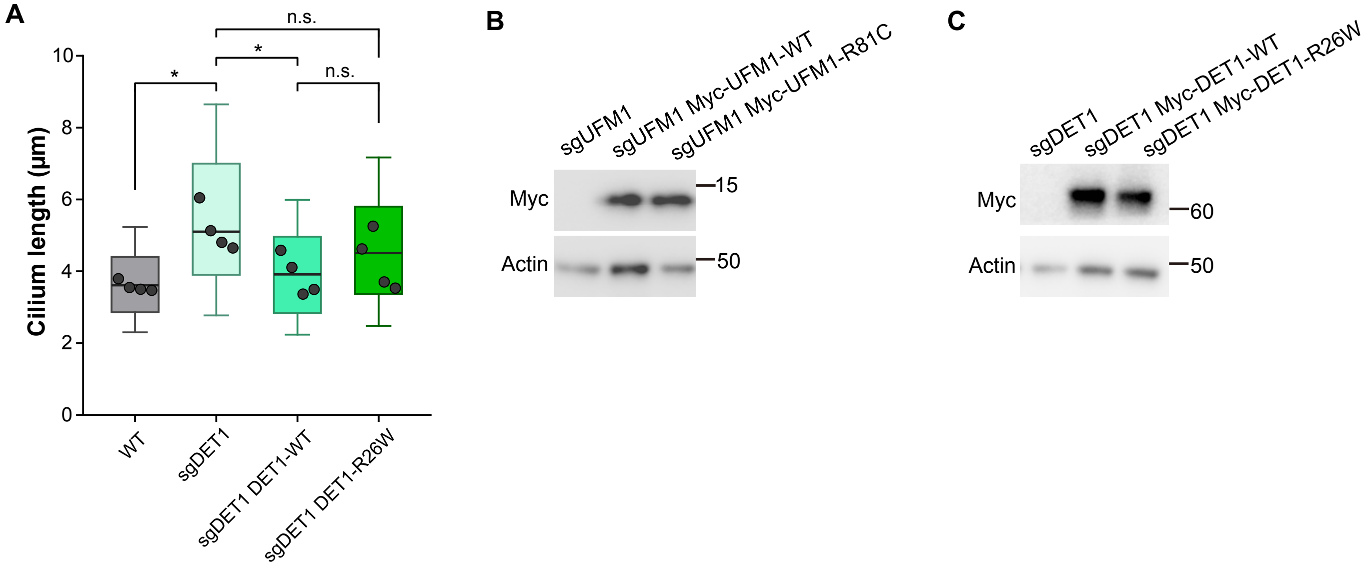


A
Cilium length (µm)
10
8
6
4
2
0
*
*
n.s.
n.s.
WT
sgDET1
sgDET1 DET1-WT
sgDET1 DET1-R26W
B
sgUFM1
sgUFM1 Myc-UFM1-WT
sgUFM1 Myc-UFM1-R81C
Myc
15
Actin
50
C
sgDET1
sgDET1 Myc-DET1-WT
sgDET1 Myc-DET1-R26W
Myc
60
Actin
50

**Figure S6. Analysis of microcephaly-linked variants in *UFM1* and *DET1*.**

**(A)** Quantification of cilium length in RPE1 wildtype (WT) cells, *DET1* knockout cells, or *DET1* knockout cells stably expressing Myc-DET1 (wildtype or R26W; labeled as KO+WT and KO+R26W, respectively). Circles show median length from 4 replicate experiments; Box and whisker plots show distribution of cilia length across all cilia analyzed ($N > 200$) with median, interquartile range, and $10^{th}/90^{th}$ percentiles indicated. Asterisks denote significance (*, $P < 0.05$).

**(B)** Immunoblot analysis of Myc-tagged UFM1 and actin expression in the indicated RPE1 cell lines.

**(C)** Immunoblot analysis of Myc-tagged DET1 and actin expression in the indicated RPE1 cell lines.
